# Long-read RNA sequencing resolves mobile mRNA identity

**DOI:** 10.64898/2026.12.14.773971

**Authors:** Michelle M. Heeney, Elise A. Boisvert, Noor M. AlBader, Muhammad Rizwan Riaz, Ning Zhang, Melissa Tomkins, Antone Jung, Sam Yanders, Mohamed El-Walid, Andrew D. L. Nelson, Edward S. Buckler, Richard J. Morris, Amy Marshall-Colon, Adrienne H. K. Roeder, Margaret Frank

## Abstract

Intercellular RNA movement coordinates development in multicellular organisms. Mobile mRNAs are widely reported in vascular plants, yet their identity, quantity, and functional significance remain debated. Our previous work shows that most reported mobile mRNAs are indistinguishable from bioinformatic noise. Here, we present a stringent framework to identify transcript origin utilizing genetic distance between tomato (*Solanum lycopersicum)* and eggplant (*Solanum melongena*) interspecies grafts. High-fidelity long-read RNA sequencing enables unambiguous discrimination between mobile transcripts and bioinformatic noise, increasing genomic resolution 150-fold and confidently identifying 347 full-length mobile mRNAs. To test transcript function after transport, we grafted SlAGP1/SlSEXT13 and ENTIRE/SlIAA9 mutant shoots onto wild-type rootstocks, allowing wild-type mobile RNAs to traffic into mutant shoots. Wild-type rootstocks partially rescued the shoot phenotypes, suggesting function of the mobile transcript. Our results establish a rigorous system for distinguishing mobile mRNAs from artifacts and demonstrate that long-read sequencing can uncover intact, functional mobile transcripts, providing new grounds for resolving the significance of mobile mRNAs in long-distance communication.

## Introduction

Biologically, signals function as carriers of information that influence the state or behavior of recipient cells. To coordinate development between organ systems, signals must travel long distances within an organism^1–9^. Grafting, an ancient horticultural technique, has been used since the early 20th century to identify and determine the potential function of mobile signaling molecules^10,11^. In recent decades, researchers have used reciprocal grafting between distinct genotypes paired with high-throughput sequencing to profile for genome-wide movement of RNAs^12–16^. Bioinformatic identification of mobile RNAs through grafting is typically based on the detection of genotype-specific sequence variants (e.g., single nucleotide polymorphisms or SNPs) used to distinguish scion- and rootstock-derived transcripts, allowing reads to be computationally assigned to their tissue of origin. These studies provided a genomic view of RNA mobility, demonstrating that hundreds to thousands of transcripts can move systemically, supporting RNA mobility as a widespread phenomenon in vascular plants^12,13,15,17–22^. In plants, a handful of transcripts and proteins have been demonstrated to function in mobile signaling associated with diverse processes, including gene silencing^23–25^, development^26–35^, and defense^36–39^. Some of these mobile signals have been experimentally shown to perform conserved movement-associated functions across multiple flowering plant lineages^32,40^. Classic examples include *FLOWERING LOCUS T (FT)*, a gene encoding an mRNA and protein that moves from leaves to the shoot apical meristem to induce systemic flowering^41^; *GA INSENSITIVE* 1 (*GAI1)* a mobile mRNA involved in leaf development^32^; and *BEL1-RELATED HOMEOTIC PROTEIN 5* (*BEL5)*, a mobile transcription factor mRNA enhancing tuber production^42,43^, along with a rapidly growing list of newly established mRNA-based molecular signals^14,16,44–46^. These examples illustrate that a subset of mobile transcripts act as long-distance signals coordinating developmental and physiological processes across flowering plants. Despite a wealth of well-documented cases demonstrating that grafting can impact root/shoot organ system traits^47–52^, and the potential for grafting to illuminate mobile molecular signaling, there is a gap in our ability to connect molecular communication with grafting-induced phenotypes. An opportunity exists to further develop hypotheses on how molecular communication results in grafting-induced phenotypes^53^.

There are three major hurdles in our understanding of mobile transcripts: (1) technical noise, (2) biological noise, and (3) demonstrating signaling function. First, technical limitations can complicate identifying truly mobile transcripts. Current approaches infer mobility indirectly rather than directly observing molecular movement, and are sensitive to technical artifacts such as sequencing errors, read misalignment, and incomplete genome annotation^54–56^. Previously, it had been hypothesized that thousands of transcripts may be involved in long-distance signaling in vascular plant species^12,13,15,17–22^. Despite the abundance of these transcripts, identifying mobile transcripts or factors consistently enriched within these sets has proven challenging^18,57^. A meta-analysis has shown that insufficient bioinformatic and experimental controls overestimate mobile transcript identity and quantity and that a high percentage, potentially over 80%, of the previously identified mobile mRNAs lack statistical support^56,58^. This overestimation is strongly linked to bioinformatic limitations, such as sequencing error rates that can approach or even exceed the frequency of informative polymorphisms used to assign transcript origin, rendering traditional population genetics-based SNP-calling approaches insufficiently robust for confident identification of mobile RNAs. Thus, many questions remain regarding the true identity, quantity, and signaling function of mobile mRNAs. Second, even when transcript movement can be reliably detected, biological sources of RNA in the vascular transport stream can make it difficult to distinguish active, regulated movement from passive transport. The capacity of an RNA to travel between tissues does not inherently imply that it communicates information. In addition to active transcript movement, multiple sources of passive RNA entry into the vascular transport stream exist. Enucleation of developing sieve elements and highly expressed transcripts in adjacent companion cells both contribute to mobile RNAs in the vascular transport stream^59–63^. Therefore, detection of a transcript in a recipient tissue alone does not necessarily indicate that it functions as a biological signal. Finally, the most fundamental challenge is determining whether a mobile transcript carries information that recipient tissues decode to produce a consistent biological outcome. A molecule can therefore only be considered a signal if it is not only transmitted but also translated to produce a consistent biological outcome^54^. Thus, transcript mobility alone is insufficient to establish signaling function.

Several methodological refinements have been proposed to improve the accuracy of detecting genuine mobile RNAs and reduce false positives, including the use of high-quality genome assemblies and homografted negative controls to identify technical error and mismapping rates^54,58,64^. Additionally, SNP-calling can be enhanced by considering co-occurring SNPs on individual reads and by ensuring that support for each SNP significantly exceeds the background from the homografted negative controls^58^. To improve polymorphism-based genotype assignments, another suggestion is to use long-read RNA sequencing^58^. Finally, by jointly evaluating all linked polymorphisms within each transcript, reads can be classified more reliably as endogenous or mobile, increasing statistical power and reducing misclassification due to sequencing errors and other bioinformatic artifacts.

Here, we address former limitations in mobile mRNA through an eggplant and tomato grafting system. Despite advancing rigorous methods with short read data, we observe substantial background noise in our short-read datasets, with most detected transcripts exhibiting low-abundance and inconsistent mobility across replicates, suggesting that many inferred mobile RNAs exhibit stochastic movement rather than consistent, biologically meaningful transport. Additionally, our short read data does not provide insight into transcript integrity, a longstanding interest of the field. To overcome these limitations, we performed high-fidelity long-read RNA sequencing, enabling confident identification of 347 full-length mobile transcripts. This serves as the highest confidence determination of transcript mobility, reflecting a 150 fold increase in determination of transcript identity. From the mobile RNAs identified in this long-read dataset, we identified mutants in two genes, *agp1* and *entire (e)*. The *agp1* mutant develops pronounced edema (cellular swelling) in its leaves, whereas *entire*, a classical leaf-shape mutant, exhibits reduced leaf segmentation, resulting in leaves with a visibly simpler morphology than wild type^65^. We show that *agp1* and *e* scions can be partially graft-rescued with wildtype rootstocks, showing evidence for functional mobile signaling. Together, our results demonstrate the importance of long-read data for identifying mobile transcripts, and reveal that at least two of these transcripts have putative signaling functions.

## Results

### Tomato and eggplant hetero-grafting provides a system for distinguishing mobile versus non-mobile transcripts

We developed a graft-compatible system between tomato (*Solanum lycopersicum* cv. M82) and eggplant (*Solanum melongena* cv. BARI06), to identify graft mobile RNAs. Interspecies grafting produced minimal effects on growth and reproductive phenotypes, indicating that these graft combinations only slightly perturb plant development (**Supplemental Figure 1**). We therefore used this system to characterize long-distance mRNA movement by performing RNA-seq on whole shoots above the graft and whole roots below the graft, and looking for the mobile transcripts in which the mRNA from one species had moved across the junction into the recipient species. Using genetically distinct polymorphisms between the two species, we are able to determine the species of origin for each transcript. All methods of identifying RNA mobility in grafted systems are grounded in genetic distance between graft partners. Tomato and eggplant offer the advantage of being fully graft compatible, while also having evolutionarily divergent genomes. The two species diverged approximately 15 million years ago^66^, but retain high chromosome-level synteny^67,68^ (**Figure 1A**). Using OrthoFinder we estimated that approximately 80% of genes between the two species are putatively orthologous, with 48% of genes conserved as syntenic orthologs based on our GENESPACE analysis^68,69^. We hypothesized that this level of conservation may support shared molecular pathways between the species, allowing heterografts to translate mobile RNAs into functional proteins, while simultaneously ensuring sufficient genomic divergence to distinguish the origin of individual transcripts between grafted organ systems. This is supported by the fourfold degenerate site divergence between tomato and eggplant being ∼17%, indicating sufficient neutral sequence diversity to distinguish species-specific transcripts using RNA-derived SNPs.

**Figure 1.**
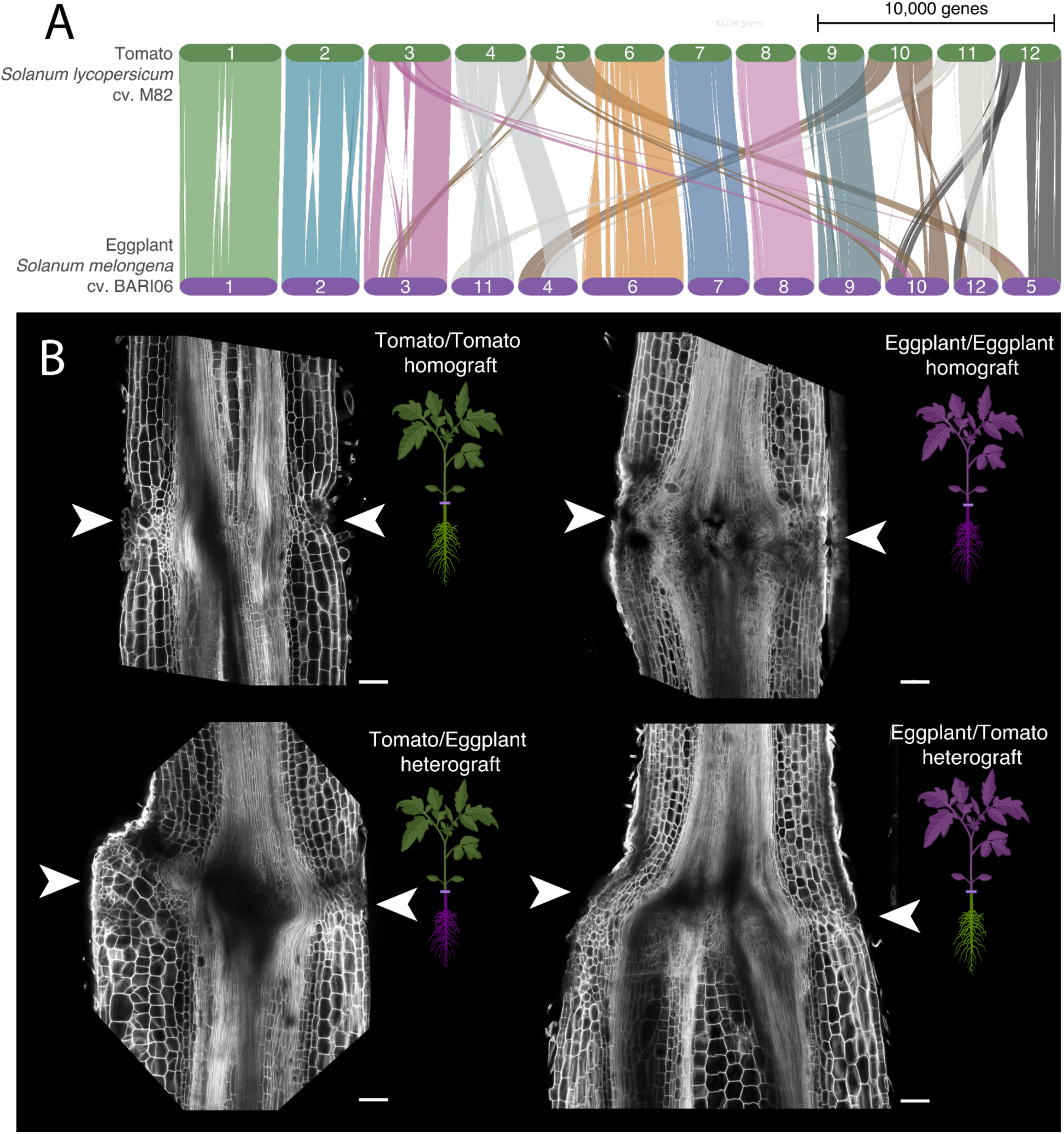
Solanaceous grafts provide a genetically distinct system for determining RNA mobility. **(A)** Synteny map among (top-to-bottom) tomato (*Solanum lycopersicum* cv. M82) and eggplant (*Solanum melongenia* cv. BARI06) genomes. Horizontal segments indicate chromosomes, and ‘braids’ represent syntenic blocks between genomes. X-axis positions are scaled by gene-rank order **(B)** Confocal micrographs of all graft combinations at 22-23 days after grafting (DAG). Tomato/tomato (upper left), eggplant/eggplant (upper right), tomato/eggplant (lower left), eggplant/tomato (lower right). All grafts observed had successful vascular bridges upon interspecies heterografting and within-species homografting ^70^. Images were selected to highlight fully connected vascular strands between the scion (shoot) and rootstock; however, due to the circular nature of the vascular ring and the optical section selected, mature vascular tissue can appear as one or two strands. Scale bars = 200 μm. White arrows mark the graft junction point, green icons represent tomato, and purple icons represent eggplant. Made in part with BioRender.

Successful long-distance transport requires functional vascular reconnection between graft partners. Consistent with their established compatibility, our anatomical analyses confirmed that tomato and eggplant heterografts form extensive vascular bridges connecting grafted scions (shoots) and rootstocks (**Figure 1B**)^70^.

### Overcoming limitations to identify high-confidence mobile transcripts

Previous work found that approximately one third of the Arabidopsis thaliana genome is influenced by circadian time^71^. To test how temporal fluctuations in source tissue transcription influences RNA mobility, we performed short-read Illumina RNAseq on grafted shoots and roots every 4 hours over a 2-day time course sampling 3-5 bioreplicates per timepoint, resulting in 28-38 replicates for each graft and tissue type across the 48 hour experiment (**Supplemental Figure 2**). As predicted, for source tissue expression we found 11 coexpression modules significantly correlated with diurnal time in homograft and heterograft networks (**Supplemental Figure 3 & Supplemental Table 1 & Supplemental Data 1**). We hypothesized that this strong temporal signature in source tissue expression would influence the composition of mobile RNAs. We also tested the extent to which interspecies grafting alters the transcriptome relative to self-grafted controls, and whether heterograft-induced transcription could bias our mobile mRNA identification pipeline. We found that interspecies grafting had a minimal impact on gene expression, with the majority of heterografts expressing ≤ 20 differentially expressed genes relative to self grafted controls, which is congruent with our phenotyping data (**Supplemental Figure 1 and 3 & Supplemental Table 2 & Supplemental Data 2 and 3**). These findings establish a baseline for detecting mRNA mobility without confounding transcriptomic effects due to heterografting.

Leveraging our interspecies grafting system we established two methods to identify mobile mRNAs: exclusive alignment (identification using uniquely mappable, species-specific variations) and SNP likelihood sorting (identification using likelihood-based inference from tandem species-specific SNPs on a read-by-read basis). First, we employed exclusive alignment by strictly mapping all of our sequencing libraries to a concatenated tomato eggplant genome, keeping only reads which mapped to exactly one location on either genome. To identify regions susceptible to cross-species misassignment, we combined 133 homograft controls with in silico sequences from a 1 bp step and 100 bp sliding window across all tomato and eggplant annotated coding sequences. We screened sequence identity across the CDS at single-nucleotide resolution and excluded regions lacking sufficient species-specific information for confident transcript assignment, which we define as “unresolvable regions” (**see Methods; Figure 2A-B & Supplemental Figure 4**). This stringent filtering substantially reduced the background of potential false-positive mobility calls. After removing these regions, 89.8% genes in tomato and 71.3% genes in eggplant had sufficient sequence information to resolve mRNA mobility. Investigating where within the body of the gene reads remained after filtering showed a strong bias towards the 3’ and 5’ end of the transcript (**Supplemental Figure 5**), which is likely due to reads spanning UTRs where polymorphisms generally accumulate at higher rates^72^.

**Figure 2.**
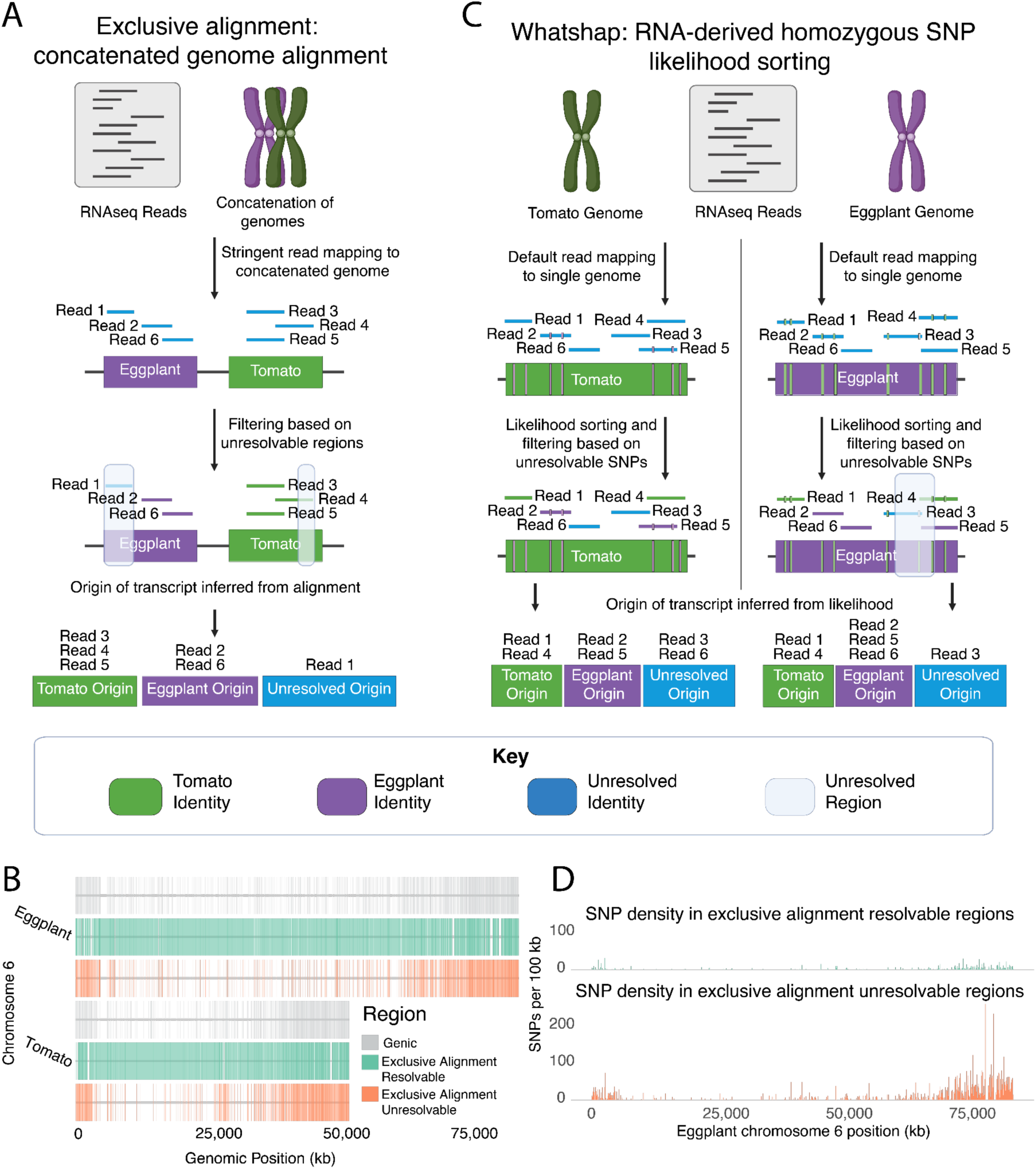
Exclusive alignment and SNP-based methods of detecting mobile RNA. Our haplotype-inspired approaches and considerations for determining the origin of a transcript for short-read RNA sequencing in eggplant (*Solanum melongena* cv. BARI06) and tomato (*Solanum lycopersicum* cv. M82) inter-species grafts. **(A)** An exclusive alignment-based analysis leveraging stringent mapping to a concatenated genome and post-alignment read filtering (unresolvable regions, i.e., regions capable of cross-mapping between tomato and eggplant, represented with translucent boxes). Made in part with BioRender. **(B)** Chromosome 6 of eggplant and tomato respectively highlighting sections of the chromosome containing regions that are resolvable through exclusive alignment, and that are unresolvable through exclusive alignment. Unresolvable regions are defined as those in which both *in silico* reads and reads from single-species homograft samples, are capable of mapping to the alternative genome (i.e., not the true genome of origin). This highlights the necessity of post-alignment read filtering. **(C)** An RNA-derived homozygous SNP likelihood sorting analysis. This method leverages relaxed mapping to a single genome followed by read-by-read likelihood sorting using the program WhatsHap^73^ where all co-occurring homozygous SNPs within an individual read are used to determine the species of origin. This is followed by post-alignment read filtering. Made in part with BioRender. **(D)** RNA-derived homozygous SNP density along chromosome 6 of eggplant split by the occurrence of a SNP within a region defined as resolvable or unresolvable through exclusive alignment, respectively. This highlights the utility of both approaches being analyzed in tandem due to the reduced SNP density within resolvable regions. Bin size is 100 kb.

To improve mobile mRNA detection, particularly within unresolvable regions that were filtered out during exclusive alignment, we incorporated a second, SNP-based method that increases sensitivity across regions with high homology between the eggplant/tomato genomes (**Figure 2B-E**). Previous research used individual SNP-calling methods, which observe one genomic position at a time across all reads, to determine transcript mobility. This approach can be confounded by sequencing error rates, limiting the power of mobile mRNA detection^56,58,64^. To overcome this limitation, we distinguished transcript identity using a likelihood model that considers the co-occurrence of all SNPs within a read simultaneously. Our SNP likelihood sorting was done in tandem with the exclusive alignment approach to ensure that all species differentiating sequence information was utilized for transcript identification (**Figure 2D**). Similar to exclusive alignment filtering, we filtered out regions where species-specific SNPs were not sufficient to determine identity. After removing these regions, we found that 11.9% genes in tomato (n= 4,252) and 13.5% genes in eggplant (n = 4,958) were still resolvable using a SNP-likelihood method. By combining our interspecies grafting system with complementary exclusive alignment and SNP-likelihood approaches, we overcome many of the bioinformatic limitations that have previously hindered mobile mRNA identification, enabling more comprehensive and confident characterization of RNA mobility.

After applying the mobile mRNA detection pipeline, we identified 20,446 of the 35,606 tomato transcripts and 18,452 of the 36,864 eggplant transcripts as mobile candidates (**Supplemental Data 4)**. Most candidates were supported by relatively few mobile reads and limited biological replication, indicating that the evidence for mobility varied substantially among transcripts (**Figure 3A-B).** This suggests that they are moving inconsistently and at low levels, and therefore the majority of mobile mRNAs are unlikely to serve as long-distance signaling molecules (**Figure 3A-B**). Despite the strong diurnal patterns observed in source tissue gene expression, we found no evidence that these temporal fluctuations influenced mRNA movement into the reciprocal half of the graft (**Supplemental Figure 3**).

**Figure 3.**
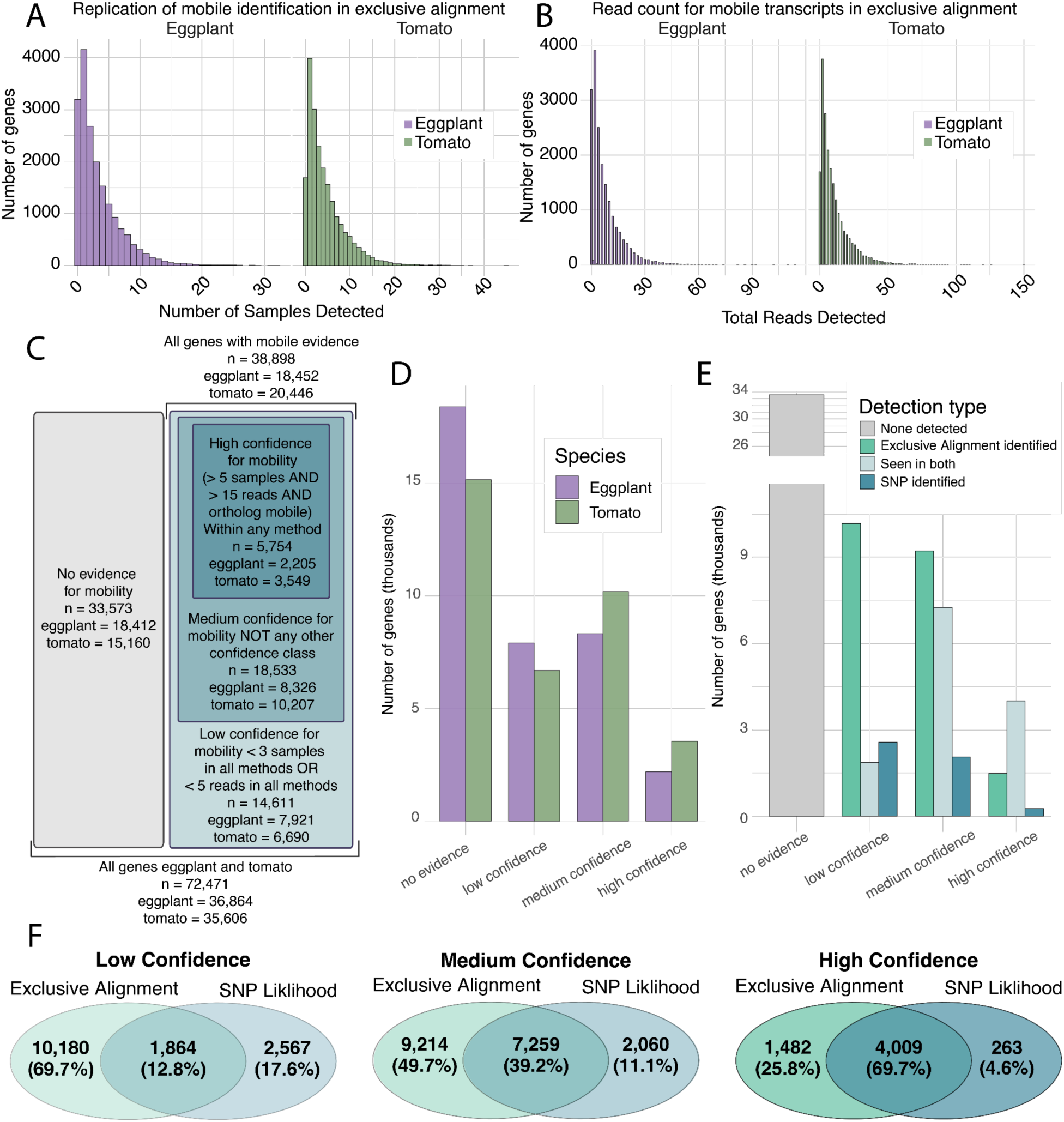
5,754 orthologous high-confidence mobile candidates identified through short-read sequencing. (**A**) The frequency with which the same gene is repeatedly detected for mobility between samples (samples where mobile transcripts from eggplant can be detected n=72; samples where mobile transcripts from tomato can be detected n=71). The majority of mobile evidence is lowly replicated in at least one method. Mobile transcripts with 0 on this graphic are found as mobile in the SNP likelihood method. (**B**) The number of reads supporting mobile detection for each gene. The majority of mobile evidence is supported by a low number of reads in at least one method. Mobile transcripts with 0 on this graphic are found as mobile in the SNP likelihood method. (**C**) Structure for confidence thresholding of mobile candidates. Four confidence classes were established from the bulk of mobile evidence based on replication across samples, the number of reads supporting mobility, and whether a syntenic ortholog in the alternative species, as defined by GENESPACE, was also found to be mobile^68^. The confidence classes are as follows: no evidence for mobility, containing 33,573 genes (18,412 in eggplant and 15,160 in tomato); low-confidence for mobility found in less than three samples across all methods or less than five reads across all methods, containing 14,611 genes (7,921 in eggplant and 6,690 in tomato); medium-confidence all genes with intermediate support and not defined by any other confidence class, containing 18,533 genes (8,326 in eggplant and 10,207 in tomato); high-confidence found in more than 5 samples, with more than 15 reads, and a syntenic ortholog defined as mobile within any given method containing 5,754 genes (2,205 in eggplant and 3,549 in tomato). (**D**) Number of genes within each confidence class, split by genome. (**E**) Number of genes in each confidence class, split by method of detection. (**F**) Percentage of shared genes within each confidence class. As confidence in mobile detection increases, so does the overlap of detection between exclusive alignment and SNP likelihood methods.

To identify and distinguish strong candidates for consistently mobile transcripts from potential biological and methodological noise, we established a thresholding system for confidence classes based on read depth, biological replication, and independent detection of syntenic orthologs. Our highest-confidence group contains genes supported by detection in > 5 biological replicates, with a read depth of > 15 mobile reads, and mobile identification of the syntenic ortholog in the other species using the same method of detection (**Figure 3C**)^68^. Our lowest-confidence group contains genes for which < 3 samples or < 5 reads across all methods provide evidence for mobility (**Figure 3C**). All mobile transcripts that do not meet the criteria for low or high-confidence are considered medium-confidence (**Figure 3C**). We observed similar numbers of transcripts from both species falling into each confidence interval from eggplant and tomato: 2,205 and 3,549 transcripts in the high-confidence group, 8,326 and 10,207 in the medium-confidence group, 7,921 and 6,690 in the low-confidence group, and 18,412 and 15,160 had no evidence for mobility from eggplant and tomato, respectively (**Figure 3D**). Higher confidence in mobility was associated with a greater proportion of genes being independently detected by both the SNP likelihood and exclusive alignment methods, increasing from 12.8% in the low-confidence class to 39.2% in the medium-confidence class and 69.7% in the high-confidence class (**Figure 3E-F**). These classifications distinguish the strength of evidence for mobility but do not by themselves establish that a transcript functions as a mobile signal.

### High-confidence mobile transcripts identified from Illumina data indicate bidirectional transcript movement

Considering the mechanism of movement through the plant vasculature (phloem), we would expect mRNAs to follow source-to-sink relationships (shoot-to-root during vegetative development). To examine the directionality of high-confidence mobile transcript movement, we categorized transcripts into three buckets: root-to-shoot, shoot-to-root, and bi-directional movement. Despite the predicted direction of movement, we found that almost all high confidence mobile candidate mRNAs move bidirectionally (3,537 in tomato ∼99.7% and 2,199 in eggplant ∼99.7%) (**Figure 4A**). We also hypothesized that meaningful mobile signals would accumulate in delivered tissue increasing their signaling potential. A previous study on mobile mRNA reports that only a subset of transcripts accumulate in recipient tissues ^15^, thus we further expected accumulation to be restricted to relatively few mobile mRNAs^15^. We found that almost all high-confidence mobile mRNAs were expressed higher in source tissue than in recipient tissue; however, we did identify 53 transcripts that showed higher abundance in recipient tissue than in source tissue congruent to our hypothesis (**Figure 4C & Supplemental Data 4**). To investigate the biological functions associated with high-confidence mobile mRNAs, we performed independent Gene Ontology (GO) over-representation analyses for tomato and eggplant. Both species showed enrichment for similar biological processes, including nucleic acid repair, regulation, and metabolism; cell cycle; and cytoskeletal organization (**Figure 4B**).

**Figure 4.**
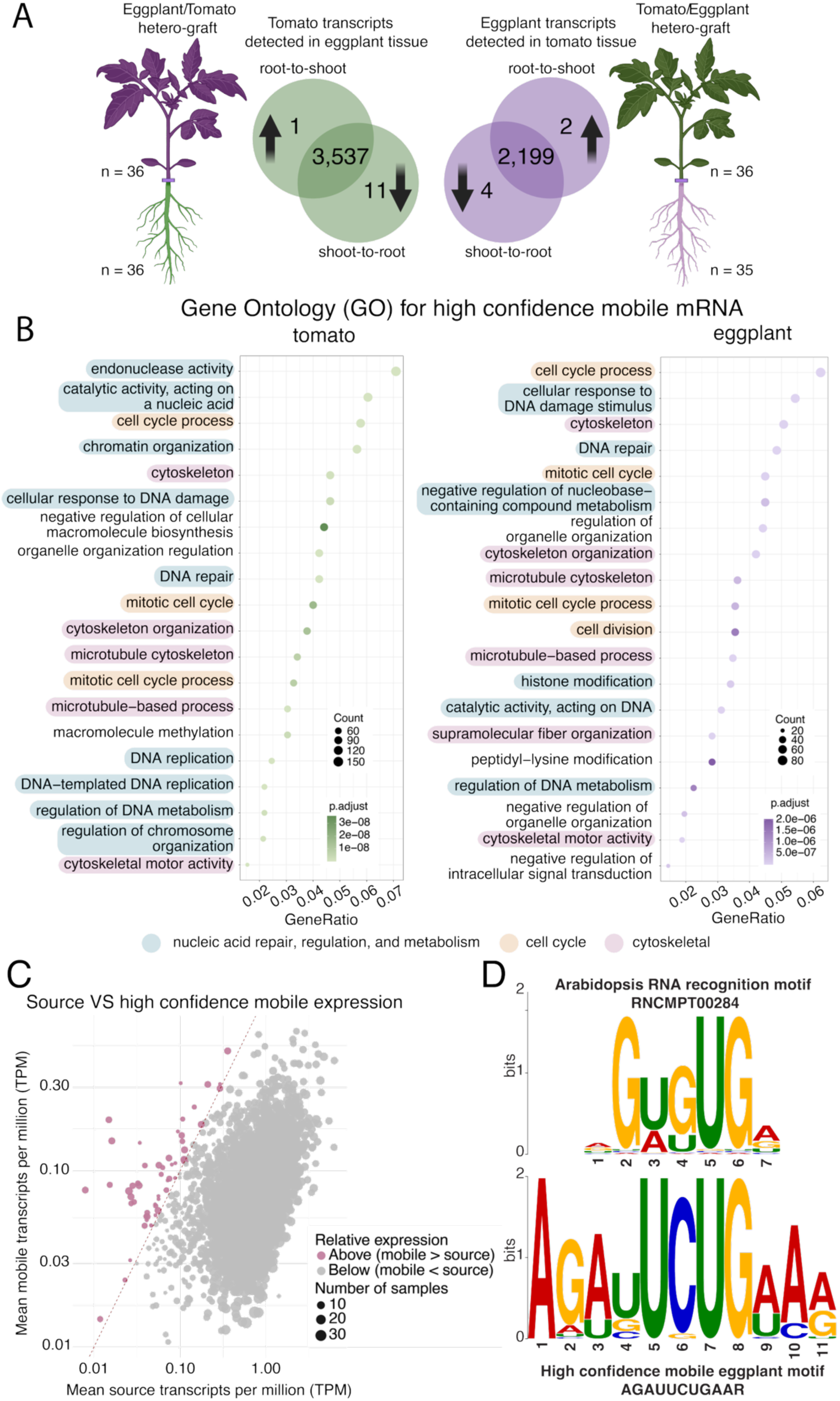
Characteristics of the highest confidence mobile mRNA candidates identified from short-read RNA sequencing (Illumina) data. (**A**) Directionality of transcript mobility among high-confidence mobile candidates, showing the proportion detected as root-to-shoot, shoot-to-root, or bidirectionally mobile. Made with Biorender. Made in part with BioRender. (**B**) Gene Ontology (GO) analysis of high-confidence mobile candidates from eggplant and tomato, showing highly similar profiles across species. Transcripts from both species show profiles for nucleic acid repair, regulation, and metabolism; cell cycle; and cytoskeletal related terms. (**C**) Comparison of transcript abundance (TPM) between source and recipient tissues for high-confidence mobile candidates using exclusive alignment data. Data was normalized to transcripts per million (TPM) using gene length and global library size scaling. Mobile transcripts generally show lower abundance in the recipient tissue than in the tissue of origin. With 53 transcripts showing higher abundance as mobile candidates than in the origin tissue. (**D**) Enriched RNA-binding protein motif identified in eggplant high-confidence mobile candidates. The motif is shown as a sequence logo representing nucleotide frequency at each position, which was identified as a significantly enriched RNA motif. Motif similarity searching against an Arabidopsis thaliana RNA-binding protein (RBP with RNA recognition motif) motif^74^ identified the closest match as RNCMPT00284 (At_0284) (p = 4.47 × 10⁻², E = 4.47 × 10⁻², q = 4.47 × 10⁻²; overlap = 7 nt; offset = −2; normal orientation), suggesting conservation of an At_0284-like binding preference.

To identify features that may influence transcript mobility, we analyzed gene length, and searched for enriched motifs within transcript coding sequences. We found that high-confidence mobile transcripts were slightly, but significantly longer on average (eggplant & tomato Wilcoxon test p-value < 2.2e-16; **Supplemental Figure 6**). We also identified eight significantly enriched sequence motifs, five motifs in eggplant high confidence mobile candidates and three motifs in tomato high confidence mobile candidates (**Supplemental Data 5**). One of the motifs significantly matched RNCMPT00284 (At_0284), corresponding to the RNA recognition motif (RRM)-containing protein AT1G76460 from *Arabidopsis thaliana*, with a 7-nt overlap in the same orientation (RNCMPT00284; Ray2013 database; p = 4.47 × 10⁻²) (**Figure 4D**)^74^. At_0284 motif was originally identified through RNAcompete profiling and represents the sequence preference of the AT1G76460 RRM domain^74^. Although the biological function of AT1G76460 remains poorly characterized, its RRM domain suggests a role in RNA recognition. The enrichment of the At_0284 binding motif among mobile transcripts raises the possibility that selective recognition by RNA-binding proteins contributes to transcript trafficking or differential RNA stability ^75,76^. The presence of this significantly enriched motif suggests these transcripts may contain sequence features recognized by RNA-binding proteins. Such interactions could contribute to transcript stabilization, protection from degradation, or recruitment into transport complexes, consistent with previous modeling that RNA-stabilization can increase long-distance RNA movement^63^. The presence of significantly enriched motifs among mobile transcripts provides candidate sequence features for testing whether RNA sequence elements contribute to selective trafficking between tissues. Together, these results suggest that high-confidence long-distance mRNA movement is a permissive but not entirely random phenomenon. However, the prevalence of mobile transcripts and bidirectional movement left us uncertain about the signaling potential of even the highest-confidence mobility class.

### High-fidelity long-read RNA sequencing provides unparalleled clarity on mobile RNA identity

To overcome the limitations of short-read RNA sequencing for confidently assigning transcript origin, we performed high-fidelity long-read RNA sequencing on shoot apices. Shoot apices were chosen because they are sites of active organ initiation and developmental patterning, and therefore we hypothesized they would be the most likely to contain mobile signaling candidates that might control development. Long-read sequences contain substantially more sequence information per molecule than short-read Illumina data, allowing more reliable discrimination between highly similar genomic regions and enabling direct assignment of transcript origin without relying heavily on SNP density or short unique regions.

We used a modified exclusive alignment pipeline (**Supplemental Figure 7**) to determine the identity of transcripts and saw a ∼150-fold decrease in genes affected by interspecies cross mapping (**Figure 5**). When considering Illumina reads, we found that 54,274 genes (75% of the combined tomato and eggplant gene set) contained unresolvable regions under exclusive alignment and therefore had the potential to generate false mobility signals if not stringently filtered (**Figure 5**). In addition, 72,421 genes (99% of the combined tomato and eggplant gene set) had no homozygous SNPs when mapped to one reference genome and therefore had the potential to generate false mobility signals. In contrast, for the long-read pipeline, only 361 genes (0.5% of the combined transcriptome) showed evidence of potential misclassification due to transcript mismapping in homograft controls, representing an approximately 150-fold reduction in misclassification potential relative to short-read approaches (**Figure 5**). Furthermore, this unresolvable set is almost entirely from plastid chromosomes (∼35%;126 of 361 to chloroplast or mitochondria) or poorly assembled regions (∼34%; 121 of 361 to unscaffolded chromosomes, i.e., ch00/chr00). Long-read RNA sequencing provides substantially greater confidence in transcript origin assignment for mobility analyses.

**Figure 5.**
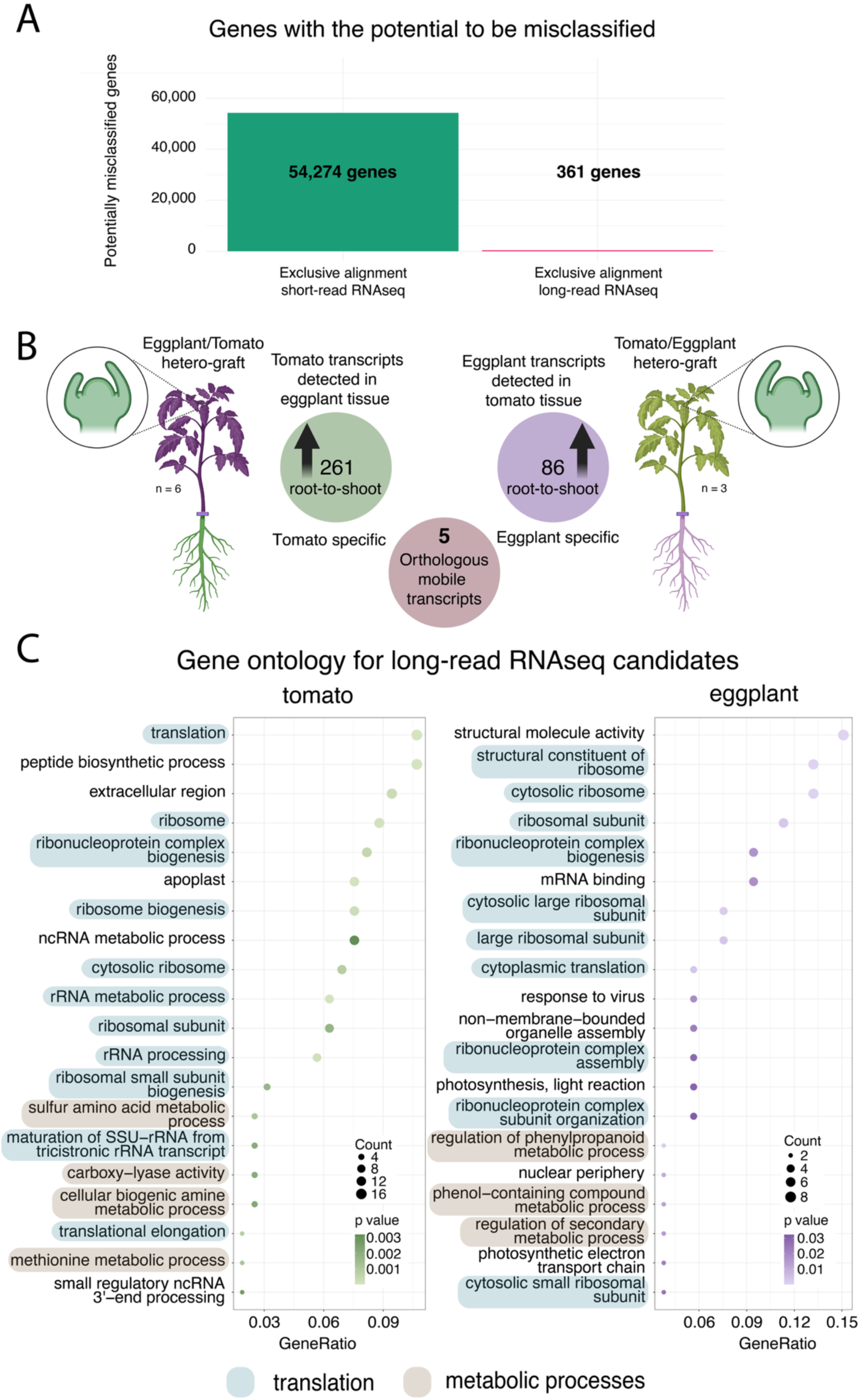
Long-read RNA sequencing provides clarity on mobile RNA identity and insight into potential signaling function in shoot apical meristems. (**A**) Genes with the potential to be misclassified across exclusive alignment (genes containing unresolvable regions within exons), SNP likelihood (genes with no SNPs within exons), and long-read RNAseq based methods (genes with transcript mismapping from homograft long-read data). The eggplant (BARI06) and tomato (M82) genomes have a combined total of 72,471 annotated genes. Short-read methods, exclusive alignment and SNP likelihood have potential to call 75% (54,274 genes) and 99% (72,421 genes) of the genes as mobile due to misclassification or lack of distinguishing genetic information respectively. Short-read methods are substantially more error prone than long-read RNAseq which showed the potential to call 0.5% (361 genes) of the genes as mobile due to misclassification. This is a ∼150 fold decrease in misclassification potential at the gene level. (**B**) Mobile transcripts identified by long-read RNA sequencing that move from the root to the shoot apex in heterografts. Five orthologs were found to be mobile in both species and this is a 4.76-fold enrichment over expectation, suggesting mobility is non-randomly conserved between tomato and eggplant orthologs. Made in part with BioRender. (**C**) Gene Ontology (GO) analysis of long-read RNAseq mobile transcripts from eggplant and tomato, showing highly similar functional profiles across species.

Long-read sequencing resolved a high-confidence set of 347 full-length mobile transcripts, substantially narrowing the thousands of candidates identified by short-read sequencing. 43 of these genes (12.2%) were also identified as high-confidence mobile transcripts in the Illumina data (5,754 transcripts). A larger portion, 263 genes (74.7%), of the mobile transcripts identified in long-read data showed some evidence of mobility in the Illumina data (38,898 transcripts). Long-read sequencing validated many transcripts initially detected in the short-read data, while also refining the candidate set. Five orthologous gene pairs, including ENTIRE/SlIAA9, a well-characterized classic regulator of leaf morphology^77–80^, were identified as mobile in both species from the long-read data (**Figure 5 & Supplemental Table 3**). This represents a 4.76-fold enrichment relative to random expectation, suggesting that these orthologous mobile transcripts may overlap due to conservation between eggplant and tomato (**Supplemental Table 4**). The identification of ENTIRE/SlIAA9 was particularly notable because genetic perturbation of this locus provided an opportunity to test whether mobility of a long-read-identified transcript was associated with biological function in the recipient tissue.

Analysis of long-read mobile transcript functions revealed patterns broadly consistent across both species. Gene Ontology representation analysis showed differential representation of categories related to nucleic acid metabolism, cellular organization, and metabolic regulatory processes (**Figure 5**). The similarity of functional profiles between tomato-derived and eggplant-derived mobile transcripts demonstrates that similar biological processes are independently represented in mobile mRNA datasets between the two species.

### Long-read sequencing identifies mobile AGP1 and ENTIRE transcripts with functional potential

To biologically validate the signaling potential of mobile mRNA identified by long-read RNA sequencing, we focused on two candidates for which genetic perturbations produced readily measurable phenotypes: SlAGP1/SlSEXT13 (Solyc08g078020) and ENTIRE/SlIAA9. These candidates provided independent opportunities to test whether a transcript identified as mobile could contribute to phenotype when supplied by a wild-type rootstock grafted onto a mutant shoot.

First, we identified a monogenic CRISPR knockout line for the long-read mobile transcript Solyc08g078020, also referred to as *SlAGP1*/*SlSEXT13* ^81,82^ (**Figure 6A-B**). The *Slagp1* allele contains an 11 bp deletion within the predicted signal peptide region of SlAGP1, resulting in a frameshift mutation (**Figure 6A-B**). To corroborate that the abnormal phenotypes were caused by this mutation, we sequenced regions with the highest predicted probability of CRISPR off-target effects and found no difference between the background and CRISPR-generated plants (**Supplemental Table 5**).

**Figure 6.**
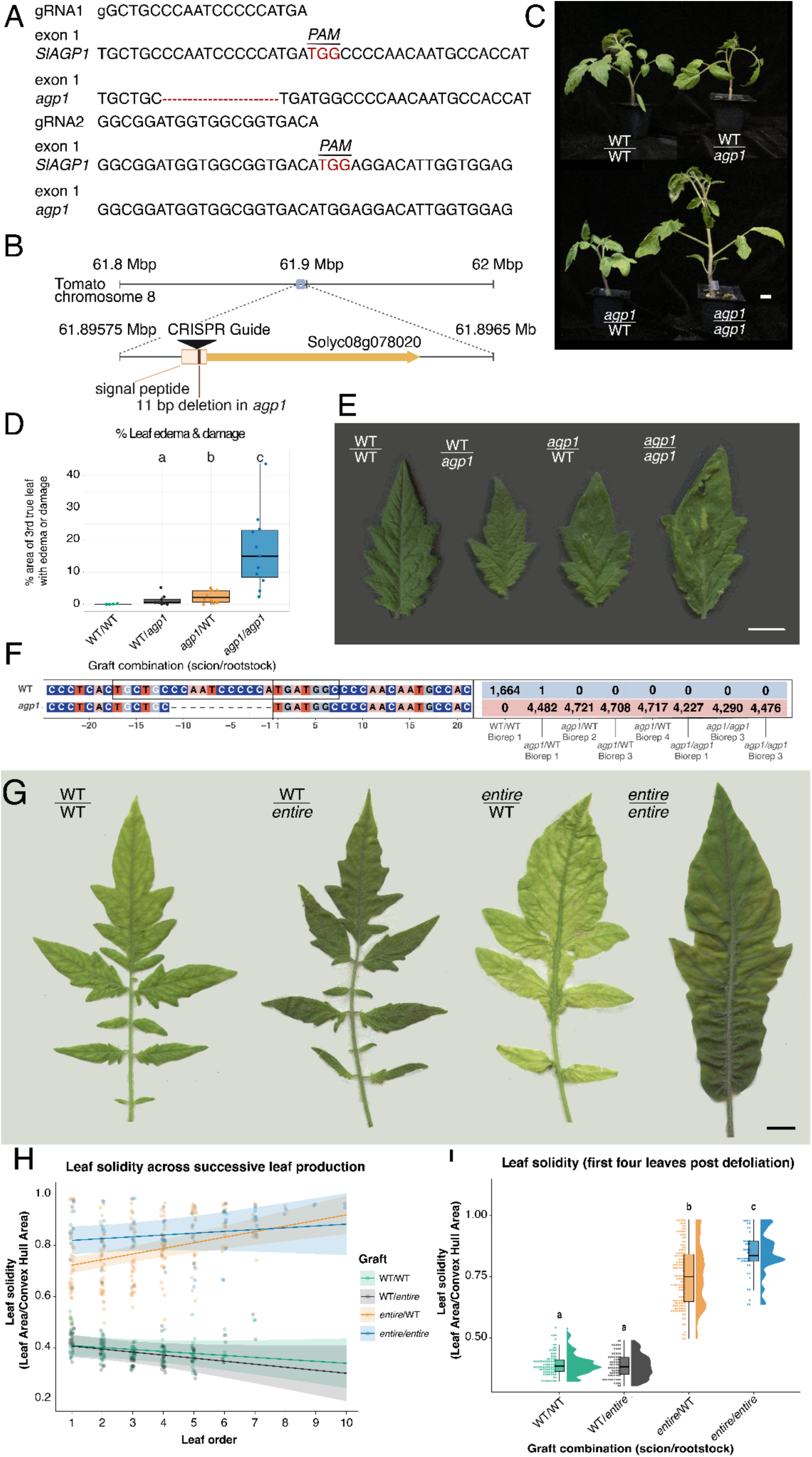
*SlAGP1/SlSEXT13* (Solyc08g078020) and *ENTIRE/SlIAA9* (Solyc04g076850) are long-read RNAseq identified mobile mRNA with partially graft rescuable phenotypes. *SlAGP1/SlSEXT13* functions in plant susceptibility to edema under high humidity water-logged conditions. The CRISPR knockout *Slagp1* is in the RG-PtoR background (Rio-Grande expressing the R gene Pto) which we will refer to as wildtype. *ENTIRE/SlIAA9* functions in leaf shape and is in the Ailsa Craig background which we will refer to as wildtype. **(A)** Edited sequence in *Slagp1,* a CRISPR-Cas9 knockout resulting in an 11 bp deletion. Two gRNAs were used to generate *Slagp1*, however only gRNA1 resulted in a change in genomic sequence. **(B)** Context of *SlAGP1/SlSEXT13* (*Solyc08g078020*) in the long arm of chromosome 8 in *Slagp1* showing the CRISPR editing site was within the predicted signal peptide region. **(C)** Representative whole-plant images of wild-type and *Slagp1* graft combinations following graft healing under high humidity conditions. The increased plant height observed in *Slagp1* homografts was visibly rescued in *Slagp1*/WT grafts. Scale bars = 1 cm. **(D)** Quantification of edema-associated damage as the proportion of affected area from the terminal leaflet of the third true leaf. Statistical significance was determined using a Kruskal–Wallis test, followed by pairwise Wilcoxon rank-sum tests with Benjamini–Hochberg correction. Statistical significance was defined as P < 0.05. **(E)** The adaxial side of representative terminal leaflets of the third true leaf from *agp1* and wildtype grafted plants exposed to high humidity conditions to promote edema growth. This highlights edema severity in leaves of the *Slagp1* homograft. Scale bars = 1 cm. **(F)** Reverse Transcriptase PCR (RT-PCR) Amplicon sequencing results of *SlAGP1* transcripts on *Slagp1* grafts. Amplicons span 444 bp of the 459 bp coding sequence. Wild-type and mutant alleles were distinguished based on the 11 bp deletion present in *slagp1*. *Slagp1* homografts show consistent presence of the knockout transcript and no presence of the wild-type transcript while the wild-type (WT) homograft shows presence of the wild-type transcript and no presence of the knockout. Wild-type *SlAGP1* transcript was detected at low abundance in rescued *Slagp1* scion tissue for *Slagp1*/WT grafts. **(G)** The adaxial side of representative leaves from *entire* and wildtype grafted plants, highlighting lack of leaflets and reduced lobing of leaves of the *Slentire* homograft. Scale bars = 1 cm. **(H)** Quantification of leaf solidity across successive leaves produced following defoliation across graft combinations. Leaf solidity was calculated as the ratio of leaf lamina area to its constrained convex hull area, with lower solidity values indicating increased leaf dissection and morphological complexity. Leaf solidity was evaluated across successive leaf positions to assess the persistence of graft-mediated phenotypic rescue during shoot regrowth. The interaction between graft combination and leaf order demonstrates that the extent of phenotypic rescue varies with successive leaf production, with *entire*/WT grafts exhibiting progressively reduced rescue in later-emerging leaves. **(I)** Comparison of leaf solidity across the first four leaves produced following post-grafting defoliation. Restricting the analysis to the first four leaves allows comparison of graft-combination effects of early leaf rescue following defoliation. Statistical significance was determined using linear mixed-effects models, followed by estimated marginal means and Tukey-adjusted pairwise comparisons. Statistical significance was defined as P < 0.05. Made in part with BioRender.

Notably, Pirona et al. (2023) identified *SlAGP1* Solyc08g078020 as an arabinogalactan protein in a root gene co-expression network associated with cell-wall formation and remodeling under PEG-mediated osmotic stress^83^. However, the functional annotation of SlAGP1 remains somewhat ambiguous, with different studies referring to this locus as AGP1 or SEXT13 ^81,82^. Under standard growth conditions, *Slagp1* plants displayed mild developmental differences relative to wild type, most notably in plant height. However, under high humidity and standing water conditions, *Slagp1* homografts developed pronounced edema-like lesions on leaves compared to wild-type homografts (**Figure 6D-E & Supplemental Figure 8**). In tomato, edema has been defined as a swelling of certain parts of the plant brought about by an excess of water which stretches the cell walls, making them very thin and the cells very large^84^. This phenotype was particularly interesting given the potential involvement of *SlAGP1* cell-wall-associated processes in osmotic stress responses.

To test whether this shoot phenotype could be rescued by mobile *SlAGP1* transcripts coming from wild type rootstocks, we generated reciprocal graft combinations between wild-type and *Slagp1* mutant plants. Wild-type rootstocks partially suppressed edema formation in *Slagp1* scions (shoot), demonstrating rootstock expression of the wild-type transcript was sufficient to confer the SlAGP1 function. In controls, *Slagp1* mutant homografts (Slagp1 mutant shoot on Slagp1 mutant root) consistently displayed extensive edemas (tissue swelling) and leaf damage (**Figure 6D-E & Supplemental Figure 8**). Quantification of edema-associated damage in leaves that developed after graft healing revealed a significantly smaller proportion of affected leaf area in *Slagp1* mutant shoots grafted onto wildtype rootstocks relative to *Slagp1* homografts (**Figure 6D & Supplemental Figure 8**).

To independently verify transcript movement, we performed RT-PCR followed by amplicon sequencing spanning 97% of the SlAGP1 coding sequence (444 bp of a 459 bp CDS) (**Figure 6F**). As expected, *Slagp1* homografts contained only the mutant allele, while wild-type homografts contained only the wild-type allele. In rescued *Slagp1* mutant shoots grafted onto wildtype rootstocks, low but detectable levels of wild-type *SlAGP1* transcript were identified within *Slagp1* scion tissue. Together, these results support *SlAGP1* as a mobile transcript capable of contributing to biologically relevant signaling across graft junctions.

Second, ENTIRE/SlIAA9 provides an independent example of a long-read identified mobile transcript associated with a graft-rescuable phenotype. ENTIRE/SlIAA9 was identified as a full-length mobile transcript in our long-read dataset and was also detected as one of five orthologous gene pairs showing mobility in both tomato and eggplant (**Figure 5 & Supplemental Table 3 & Supplemental Data 4**). Because ENTIRE/SlIAA9 has a well-characterized developmental phenotype, we asked whether grafting could similarly provide evidence for biological activity of the mobile transcript. We generated reciprocal graft combinations between the *entire (e)* mutant and wild-type (cv. Alisa Craig) plants. We quantified the lobbiness of leaves following graft establishment, defoliation, and development of new leaves. Compared with *entire* mutant homografts, *entire* mutant scions grafted onto wild-type rootstocks showed a partial rescue of leaf serration and leaflet formation (**Figure 6G-I & Supplemental Figure 9)**. The partial graft rescue observed for ENTIRE/SlIAA9 provides a second, independent example in which a long-read identified mobile transcript is associated with phenotypic complementation following grafting. Although the extent and mechanism of rescue differed between the two genes, these experiments demonstrate that long-read sequencing enriches our likelihood of discovering mobile transcripts associated with putative signaling function.

## Discussion

Long-distance transport of mRNA offers a compelling framework for coordinating development between plant organs, yet its biological scope has remained contentious^54,58,64,85^. Numerous studies have reported the movement of thousands of transcripts across graft junctions; however, the majority of these transcripts show minimal cross-species overlap, move at low abundance relative to endogenous transcripts, and have unclear functional relevance to signaling, making this class of macromolecule particularly enigmatic as a long-distance signal. A central challenge has been distinguishing genuine inter-organ RNA transport from analytical artifacts arising from sequencing error, RNA modifications, genomic similarity, and read misassignment, particularly in closely related graft partners^58^. As a consequence, disagreement within the field has often reflected uncertainty regarding the scope and impact of mRNAs as putative signaling molecules. Critically, through the application of long-read sequencing, we transformed the analytical landscape of mobile RNA detection. Under short-read approaches, nearly every expressed gene required some degree of post-alignment filtering to confidently assign transcript origin, indicating that classification uncertainty represented a pervasive background drowning out any true signal. In contrast, long-read RNA sequencing revealed 347 mobile transcripts while reducing ambiguous loci to fewer than 400 transcripts across both species, effectively collapsing a genome-wide uncertainty problem into a small, definable subset of unresolvable transcripts. The composition of this unresolvable set is almost entirely from plastid chromosomes (∼35%; 126 of 361) or poorly assembled regions (∼34%; 121 of 361). We were able to identify a high-confidence set of mobile transcripts that includes full-length mRNAs and reveals conserved functional categories (GO) across species. Our finding that two mobile mRNAs, *SlAGP1/SlSEXT13* and *ENTIRE/SlIAA9*, retain their function after transport from root to shoot across a graft suggests that full-length mobile mRNAs are likely to act as functional mobile signals. Rather than attempting to extract identity from ambiguity, long-read sequencing provides confidence and clarity to identifying mobile transcripts.

Viewed through the lens of biological communication, these findings suggest that much of the historical controversy surrounding mobile mRNA reflects challenges inherent to observing information transfer within a noisy channel^86^. The vascular system serves as a transport medium that contains both meaningful signals and an abundant macromolecular background. Additionally, when analytical noise obscures biological variation, distinguishing signal from noise becomes inherently unstable. By substantially reducing misclassification error, long-read sequencing effectively lowers bioinformatic noise, enabling confident transcript classification.

Phloem transport is the most evidence-supported route for long-distance mRNA movement, with classical pressure–flow models predicting largely unidirectional bulk flow within individual sieve elements (like independent pipes in a plumbing system) from source-to-sink tissues (generally shoot-to-root). However, we observe evidence of bidirectional movement in the majority of our high-confidence mobile transcripts from short-read data. Revealing a gap in our understanding of phloem physiology. The phloem is made up of a network of sieve tubes operating in parallel and simultaneously connecting distinct source–sink pairs, allowing transport toward multiple sinks at the same time^87^. The observation that many transcripts appear to move in both root-to-shoot and shoot-to-root directions may reflect the organization of the phloem as a branched network of independent source–sink pathways, in which different sieve tubes can simultaneously carry flow in seemingly opposing directions^18^.

Two previously competing interpretations have been proposed for the purpose of phloem mobile RNA movement: that mobile RNAs constitute an information superhighway or are largely passive by-products of phloem transport via recycling of carbon and nitrogen skeletons to metabolically active sink tissue^18,27,61,85,88–91^. However, the ratio of RNA to other metabolites in phloem is low–so the hypothesis that RNA is moving solely to deliver nitrogen, carbon, or phosphorus is unlikely^92–97^. DNA replication and RNA transcription is very energetically inexpensive to the cell–with some estimates that it is nearly 99-fold less expensive than translation^98^, explaining generally why there appear to be numerous RNA transcripts that are never translated^99,100^. Perhaps this recycling system is less functional from a resource use perspective, but by moving unnecessary RNAs into the phloem they reduce the internal transcriptomic clutter/burden of the companion cells. This supports a new model where there is either a highway filled with litter or a recycling bin where under the right conditions ‘one man’s trash is another man’s treasure’. This would explain the large fraction of transcripts which appear capable of entering vascular transport in our short-read sequencing.

Under this model, there is high capacity for phloem-based movement, but most transcripts may represent RNAs that are fragmented, degraded, or targeted for degradation, with a smaller subset of full-length transcripts capable of signaling mixed in. Recent work identifying specific cis-elements that promote long-distance mRNA movement supports the idea that sequence features can confer or enhance mobility on otherwise non-mobile transcripts, suggesting that mobility may depend on the stabilization and transport of particular RNA molecules within a broadly permissive system^101^. Consistent with this model, mobile transcripts are frequently not the most abundant transcripts at their site of origin, suggesting that their persistence and protection, not solely abundance, govern successful long-distance transport. In this framework, functional mobile RNAs do not arise from a uniquely mobile class of transcripts but emerge through selective stabilization within a broadly permissive transport system. Within this littered highway of short-read data, a reproducible subset exhibits conserved cross-species functional GO categories and enrichment for a known RNA-binding protein motif. The enrichment of RNA-binding protein motifs among high-confidence eggplant mobile transcripts provides mechanistic insight into how a transcript might gain mobility before taking on a signaling role. Association with RNA-binding proteins could protect transcripts from degradation, facilitate phloem loading, or promote unloading in recipient tissues. Rather than transcript identity alone dictating mobility, ribonucleoprotein assembly may determine which RNAs persist long enough to exert biological effects. The conserved functionality across species can also be seen for the transcripts from long-read sequencing, which represent translation-capable mobile molecules. This data supports a hierarchical model in which mobility exists along a continuum of trash to signal, shaped by transcript stability, ribonucleoprotein interactions, and tissue context.

The function of mobile RNAs remains elusive and requires further research. Although the GO terms from the short-read data initially raised the possibility that these mobile transcripts may be involved in processes like the coordination of cell division across distant tissues, the preparation of recipient tissues for growth, and the support of structural remodeling during signaling, the uncertainty surrounding transcript identity in the short-read dataset makes these interpretations difficult to draw confidently. Rather than assigning specific biological functions to this broader set of transcripts, the long-read data provides a more reliable starting point for understanding what these mobile RNAs may be doing. The GO analysis of long-read mobile transcripts identified representation of categories related to nucleic acid metabolism, cellular organization, and metabolic regulation in both species. While these categories do not establish a specific signaling role, their conservation across tomato and eggplant suggests that mobile transcripts may not represent an entirely random collection of RNAs remaining full length within the vascular system. Long-read sequencing may therefore both refine transcript lists and increase the probability of identifying signaling molecules by allowing us to focus on transcripts that are confidently assigned and remain intact after transport.

The observation that more than one long-read-identified transcript showed evidence of graft-rescuable phenotypes also distinguishes transcript mobility from signaling function. ENTIRE/SlIAA9 and SlAGP1/SlSEXT13 were independently identified as full-length mobile transcripts, yet their associated phenotypes and degrees of graft rescue differ. Thus, mobility alone does not predict the magnitude or nature of a biological effect in recipient tissue. Instead, these examples suggest that functional mobile RNAs may occupy a spectrum in which transcript abundance, stability, localization, translation, and recipient-tissue context determine how much transported RNA produces a measurable phenotype.

SlAGP1/SlSEXT13^81,82^ was identified exclusively through long-read sequencing, as short-read data could not resolve its coding sequence. *Slagp1* scions grafted onto wild-type rootstocks showed partial suppression of the edema phenotype, and amplicon sequencing detected wild-type SlAGP1 transcript in rescued scion tissue, supporting its potential role as a mobile transcript contributing to signaling across the graft junction. However, the functional annotation of this locus remains ambiguous, since studies refer to it as AGP1 or SEXT13^81,82^. However, a prior study associated this locus to cell-wall remodeling under osmotic stress^83^ and given the observed edema phenotype there is potential involvement of this protein in cell-wall processes contributing to how recipient tissues respond to changes in water availability or maintain cell-wall integrity under stress. The relatively low abundance of the wild-type transcript in rescued scion tissue also raises questions about its mechanism of action. We cannot distinguish whether a small transcript dose suffices, the protein moves, or if the transcript reaches only a few cells. Nevertheless, the combination of full-length transcript identification, graft-mediated phenotypic rescue, and detection of the wild-type transcript in recipient tissue makes SlAGP1 an interesting candidate for further investigation.

ENTIRE/SlIAA9 is one of five orthologous pairs identified through long-read RNA sequencing and provides a second graft-rescuable phenotype. ENTIRE encodes an Aux/IAA repressor that restricts auxin response along the leaf margin through interactions with auxin response factors (ARFs), and loss of function produces the simplified leaf of the *entire* mutant^77–80^. Previous work has shown conflicting results regarding whether or not this type of developmental phenotype could be rescued through grafting. While Kim et al. (2001) identified a graft mobile mRNA that alters leaf morphology^28^, Menda et al. (2006) examined reciprocal grafting across 61 tomato morphological mutants, including *entire*, and found little evidence for systematic transmission of mutant phenotypes between graft partners^102^. However, differences in experimental design (such as defoliation), developmental stage, grafting conditions, and phenotypic measurements may explain the differences between these observations. The trend of decreased rescue across successive generations led us to hypothesize that the transcript’s signal dilutes with each new leaf or with distance from the rootstock. However, precedent exists for other Aux/IAA transcript movement. The melon CmF-308 transcript was demonstrated to move from infiltrated leaves to the shoot apex and expression of this transcript under a phloem-specific promoter in tomato altered auxin sensitivity and affected root development, shoot branching, and flowering^103^. All of our observations led us to hypothesize that ENTIRE/SlIAA9 transcripts might influence developmental programs in distant tissues through translation of the mRNA allowing the protein to interact with endogenous ARFs. Our findings support functional graft-transmissible RNAs contributing to phenotypic rescue, while also highlighting the importance of distinguishing genuine RNA mobility from technical artifacts in sequencing-based analyses.

More broadly, these findings position long-distance RNA movement as a potentially evolvable layer of systemic regulation. If functional mobile RNAs arise through stabilization within an existing background of transcript flux, then new signaling capacity may evolve through incremental changes in RNA–protein interactions rather than the emergence of entirely new transport pathways. This model generates clear predictions: functional mobile transcripts should exhibit enhanced association with RNA-binding proteins, increased structural stability, or sequence features that promote vascular persistence. By resolving transcript identity with high confidence, this work shifts the central question of the field from whether mRNAs move between plant organs to which mobile transcripts carry biological information, how they acquire signaling function, and why evolution has retained this mode of long-distance communication.

## Methods

### Plant materials and growth conditions (Illumina data)

To achieve similar stem diameters between species at the time of grafting *Solanum melongena* var. BARI06 (eggplant) seeds were planted 1 week before *Solanum lycopersicum* var. M82 (tomato) seeds were germinated. Eggplant seeds were planted 1 cm deep into Lambert LM-111 soil. To enhance consistent germination, tomato seeds were treated with 50% bleach for 30 seconds to scarify the seed coats, then rinsed five times with sterile distilled water. Tomato seeds were germinated on wet paper towels in Phytatrays (Sigma-Aldrich) and placed in the dark for 72 hours. They were then transferred to growth chamber long-day conditions for an additional 72 hours and subsequently transplanted into Lambert LM-111 soil. Four days later, all plants were transplanted into Turface (Profile Products LLC; Mfg. Number: BFMVP5004), to help prevent soil from adhering to the roots during harvest. Tomato and eggplant seedlings were grown in climate-controlled chambers set to 23°C with 16:8 day/night light cycles under F54T5/841/HO fluorescent bulbs (500–800 µmol·m-2·s-1).

### Plant growth conditions and grafting (Illumina data)

20-day-old eggplant seedlings and 13-day-old tomato seedlings, with similar stem diameters, were joined with a tube graft (where the rootstock and the scion/shoot are cleanly severed below the cotyledons and rejoined together) at the hypocotyl^10^. Grafts were performed in each of the following combinations: tomato/tomato, eggplant/eggplant, tomato/eggplant, and eggplant/tomato. Grafts were held together with tubes constructed in-house from 2mm hollow pony bead lacing (Item # 10489966; Michael’s Crafts). Grafted plants were bottom-watered, covered with plastic domes, and placed under a shade cloth in the growth chamber for 5 days. On day 6, plants were returned to 16/8 long day conditions (500–800 µmol·m−2·s−1). Plastic domes were vented 7 days after grafting (DAG) and removed 14 days after grafting.

### RNASeq library preparation and sequencing (Illumina data)

177 independent plants grown and grafted at the same time (June 10th, 2021) were collected 21-23 DAG (July 1st and 3rd, 2021) in 4-hour intervals across the three-day period, beginning at 6 pm (July 1st, 2021) and ending at 2 pm on (July 3rd, 2021). This design allowed each time of day to be sampled on two consecutive days. At each time point, root and shoot samples were collected in blocks consisting of 3 to 4 replicates of each graft combination (tomato/tomato, eggplant/eggplant, tomato/eggplant, and eggplant/tomato). Shoot samples consisting of the whole scion were cut 1 cm above the graft junction, and root samples consisting of the whole rootstock were cut 1 cm below the graft junction. Shoot and root samples were immediately flash-frozen in liquid nitrogen, with one shoot and one root harvested per replicate of each graft type per time point. Shoot and root samples were stored at −80 °C, ground in liquid nitrogen and RNA extracted from each sample using a TRIzol reagent (Thermo Fisher Scientific, Waltham, MA, USA), and purified using the Monarch® Total RNA Kit (NEB #<u>T2010</u>). RNA quality and integrity were assessed by NanoDrop™ (Thermo Scientific, MA, USA). Samples with low purity were cleaned and concentrated using the Monarch Spin RNA Cleanup Kit (NEB# T2050S). RNA-seq libraries were then generated from Poly(A) mRNA-enriched samples using the Amaryllis Nucleics Full Transcript Library Prep kit (YourSeq Duet, https://amaryllisnucleics.com/kits/duet-rnaseq-library-kit). Library preparation was done at Amaryllis Nucleics, and sequencing was done at the University of California, Berkeley Genomics Center. The libraries were sequenced on two patterned Illumina NovaSeq S4 150 PE flow cells using a PCR-amplified RNA-seq library preparation. Although index hopping is a recognized potential source of cross-sample contamination on patterned flow cells, the available sequencing metadata do not permit direct estimation of the index-hopping rate. Importantly, the study included extensive tomato/tomato and eggplant/eggplant homograft controls, which provide an empirical estimate of background opposite-species read assignment under the same sequencing and analysis conditions. All sequencing data are available on NCBI SRA under submission ID SUB16286472.

### Plant materials, growth conditions, and phenotype collection

Eggplant and tomato seeds were germinated as previously described. After grafting plants were subsequently moved to a room in the Gutermann Bioclimatic Greenhouse. When graft healing was complete, plants were transplanted into 2-gallon pots. The greenhouse was temperature controlled to the range of 21-25°C with 14:10 day/night light cycles.

Four graft combinations were used (scion/rootstock): tomato/tomato (n = 25), tomato/eggplant (n = 25), eggplant/tomato (n = 14), and eggplant/eggplant (n = 14). Flowering time and plant height were recorded between 54 and 69 days after grafting (DAG). Flowering time was defined as the number of days from grafting to the first open flower. Plant height was measured from the soil surface to the plant apex. After all other phenotyping was complete, 4–6 plants per graft combination were randomly selected for leaf morphometric analysis. From each plant, three fully expanded mature leaves were collected as biological replicates. For eggplants whole leaves were analyzed and for tomatoes the terminal leaflet was analyzed. Leaves were imaged and analyzed using FIJI (ImageJ v2.0)^108^. Box plots were made using the average value of each biological replicate and all technical replicates were plotted as points. The following parameters were quantified: leaf area, perimeter, circularity (4***π***(Area)/(Perimeter^2^)), roundness (4(Area)/(***π***\*Major Axis^2^)), and aspect ratio (length-to-width ratio).

### Plant materials and growth conditions (PacBio Kinnex data)

Both *Solanum lycopersicum* var. M82 (tomato) and *Solanum melongena* var. BARI06 (eggplant) seeds were treated with 50% bleach for 30 seconds to scarify the seed coats, then rinsed five times with sterile distilled water. This was followed by a 10 minute incubation with 10% (w/v) Trisodium Phosphate (TSP) to control for potential Tobacco Mosaic Virus (TMV), then rinsed five times before placing on wet paper towels in Phytatrays (Sigma-Aldrich). Eggplant was germinated 5 days earlier than tomato to achieve similar stem diameters between species at the time of grafting. To enhance consistent germination, all seeds were placed in 72 hours dark followed by 72 hours long day conditions in the growth chamber. Followed by planting 1 cm deep into Lambert LM-111 soil. Four days later, all plants were transplanted into Turface. Tomato and eggplant seedlings were grown in climate-controlled chambers set to 23°C with 16:8 day/night light cycles under F54T5/841/HO fluorescent bulbs (500–800 µmol·m-2·s-1).

### Plant growth conditions and grafting (PacBio Kinnex data)

16-day-old eggplant seedlings and 11-day-old tomato seedlings, with similar stem diameters, were joined with a tube graft on the hypocotyl, below the cotyledons^10^. Grafts were performed in each of the following combinations: tomato/tomato, eggplant/eggplant, tomato/eggplant, and eggplant/tomato. Grafts were held together with tubes constructed in-house from 2mm hollow pony bead lacing (Item # 10489966; Michael’s Crafts). Grafted plants were bottom-watered, covered with plastic domes, sealed with saran wrap, and placed under a shade cloth in the growth chamber for 5 days. On day 6, plants were returned to 16/8 long-day conditions light (500–800 µmol·m−2·s−1) and plastic domes were vented. Domes were removed 7 days after grafting.

### RNASeq library preparation and sequencing (PacBio Kinnex data)

A total of 400 independent plants were grown and grafted simultaneously. Shoot apices were collected 17 days after grafting. For each biological replicate, ten shoot apices from each graft combination (tomato/tomato, eggplant/eggplant, tomato/eggplant, and eggplant/tomato) were pooled. Ten biological replicates were generated per graft type. Samples were immediately flash-frozen in liquid nitrogen and stored at −80 °C until processing.

All graft type samples were processed on independent days to minimize the possibility of cross-species contamination. Frozen apex tissue was ground to a fine powder in liquid nitrogen, and total RNA was extracted using the RNeasy Plant Mini Kit (Qiagen) according to the manufacturer’s instructions. RNA concentration was measured using a Qubit Fluorometer (Thermo Fisher Scientific), and RNA integrity and potential genomic DNA contamination were assessed using a Fragment Analyzer (Agilent Technologies). Only samples with RNA integrity number (RIN) ≥ 7 were used for downstream applications.

Samples showing evidence of genomic DNA contamination were treated with DNase I (Thermo Fisher Scientific, Cat. No. 18068015) according to the manufacturer’s protocol. Following DNase treatment, RNA was purified using the RNeasy MinElute Cleanup Kit (Qiagen). RNA concentration and integrity were reassessed by Qubit and Fragment Analyzer prior to library preparation.

Full-length cDNA libraries were prepared using the PacBio Iso-Seq Express Template Preparation protocol in combination with the PacBio Kinnex™ RNA kit (Pacific Biosciences) according to the manufacturer’s instructions. High-quality total RNA was used for first-strand cDNA synthesis followed by amplification and library construction optimized for full-length transcript sequencing. Libraries were prepared using SMRTbell® library construction chemistry compatible with SPRQ sequencing reagents.

For all steps from RNA extraction to library preparation, all graft combinations were prepared on separate days to ensure no cross contamination between graft types. Sequencing was performed at the University of Delaware Genomics Center using the PacBio Revio platform. Libraries were sequenced across multiple PacBio Kinnex SMRT Cells using SPRQ chemistry to generate highly accurate long-read HiFi data. All graft type samples were run on independent flow cells to minimize the possibility of barcode swapping based contamination. All raw sequencing data have been deposited in the NCBI Sequence Read Archive (SRA) under submission ID (SUB16286472).

### Tissue collection, propidium iodide staining, and graft compatibility (as described in^105^)

At the time of RNA-seq sample collection, graft junctions and the tissue 1 cm above and below each junction were collected and fixed in formalin–alcohol–acetic acid (FAA; 10% formaldehyde, 5% acetic acid, 50% ethyl alcohol). Tissue was placed in tissue cassettes (Sakura Finetek USA, Inc., 4117-01), transferred into ice-cold FAA, infiltrated under vacuum for 2–4 h, and stored in fresh FAA at 4°C overnight. The next day, tissue was dehydrated through an ethanol series, rehydrated, and stained with 20 µg·mL⁻¹ propidium iodide (PI; Acros Organics, CAS 25535-16-4) for 1 h, then rinsed in phosphate-buffered saline. Tissue was dehydrated again in the dark and gradually transferred into methyl salicylate, then cleared in 100% methyl salicylate at 4°C for 2 weeks. PI staining and clearing were used to confirm vascular connectivity across graft junctions, which were imaged on a Zeiss LSM880 confocal microscope with a 514 nm argon laser.

### Generation of the *Slagp1* mutant line

The *Slagp1* knockout was generated by the methods described in^109^ and is maintained in the Plant Genome Editing Database (PGED; http://plantcrispr.org/). To mutant the AGP1 in tomato (*Solanum Lycopersicum*), we designed two guide RNAs (gRNA1:<u>g</u>GCTGCCCAATCCCCCATGA and gRNA2:GGCGGATGGTGGCGGTGACA; “g” represents a manually added “G” to accommodate the transcription initiation requirement of the U6 promoter if the first nucleotide is not a G at target sites) targeting the first exon of *AGP1* using the software Geneious R11. Each gRNA cassette was cloned to a Cas9 expressing binary vector (p201N:Cas9) by Gibson assembly^110^. *Agrobacterium* cells (AGL1) carrying each gRNA/Cas9 construct were pooled together and used for transformation into the tomato cultivar Rio Grande PtoR (RG-PtoR).

### Validation of the *Slagp1* mutant allele

To validate CRISPR/Cas9-mediated editing of AGP1 in tomato plants, genomic DNA was extracted from young leaf tissue of wild-type RG-PtoR plants and the mutant line *Slagp1*. The genomic region spanning the predicted guide RNA target sites was amplified by PCR using locus-specific primers (FWD: CCGACTAAATTCCAATTATAAGATGC & REV: GCTACACTTCCAATAATTGCTACC) flanking the expected Cas9 cut sites. PCR amplification was performed using a high-fidelity DNA polymerase, and amplicons were verified by agarose gel electrophoresis. PCR products were purified using the ExoSAP-IT Express PCR Product Cleanup Kit (Thermo Fisher Scientific) according to the manufacturer’s instructions. Purified amplicons were submitted for Sanger sequencing (Plasmidsaurus, Eugene, OR, USA). Sequencing reads were aligned to the wild-type AGP1 reference sequence to identify the 11 bp homozygous CRISPR-induced mutation based on the presence of a consistent indel at the target site of guide RNA1 no mutations at the target site of guide RNA2 and the absence of mixed sequencing peaks in chromatograms.

To evaluate potential off-target mutations caused by CRISPR/Cas9, CRISPR-P 2.0 software^111^ was used to identify off-target candidates using the reference genome SL3.0. Sites with off-target scores greater than 0.05 were identified (**Supplemental Table 5**). These sites were amplified and sequenced in the mutants and wildtype plants. No off-target mutations were identified in any of our *Slagp1* mutants. Note: 500 bp up and downstream of Ch00:+10878696 and Ch01:+37045765 are identical, thus the same sequencing was used to validate both.

### *Slagp1* graft-based mutant rescue

Tomatoes (*Solanum lycopersicum agp1* mutant line and *Solanum lycopersicum* wild-type RG-PtoR) were surface sterilized as described above. Seeds were germinated for 72 h in darkness followed by 72 h under long-day conditions before being transplanted into Lambert LM-111 soil. Seedlings were grown for 3 weeks before grafting under 16:8 h light:dark conditions with a light intensity of 500–800 µmol m⁻² s⁻¹. The growth chamber was maintained at 23°C and 60% relative humidity. During the graft healing period and humidity treatment, relative humidity within the plastic domes was monitored using Govee hygrometers and ranged from 90–95%.

Seedlings with similar stem diameters were joined by hypocotyl grafting below the cotyledons as previously described, except that graft unions were secured using 1.5-mm silicone-top grafting clips (Johnny’s Selected Seeds, Albion, ME, USA) rather than custom grafting tubes^10^. Following grafting, plants were bottom-watered, covered with plastic domes, and placed beneath shade cloth for 3 days. After the initial healing period, plants were maintained with approximately 4 cm of standing water per tray. Plastic domes remained in place for plants experiencing humidity treatment until sample collection.

For the first iteration of the experiment, samples were collected 14 days after grafting. The following graft combinations were analyzed: WT/WT, WT/*agp1*, *agp1/agp1*, *agp1*/WT. Leaves were imaged using a flatbed scanner. Edema and other damage on the terminal leaflet of the third true leaf were manually segmented, and the percentage of total leaf area affected was quantified. Statistical analyses were performed in R using the dplyr^112^, ggplot2^113^, rstatix^114^, ggpubr^115^, multcompView^116^, and stringr^117^ packages. Percent leaf area affected was compared among groups using a Kruskal–Wallis test, followed by pairwise Wilcoxon rank-sum tests with Benjamini–Hochberg (BH) correction for multiple comparisons. Factor levels were ordered according to median damage, and effect sizes for pairwise Wilcoxon tests were calculated using rstatix^114^. Boxplots were generated using ggplot2^113^, with jittered points representing individual observations. Statistical significance was indicated using compact letter displays or annotated adjusted p-values.

For the second iteration, the experiment was conducted as a randomized complete block design, with six trays serving as blocks. The following graft combinations were analyzed: WT/WT, WT/*agp1*, *agp1/agp1*, *agp1*/WT, *agp1*/Eggplant, WT/Eggplant. Each tray contained 2–4 plants, depending on graft survival, for each graft combination, resulting in an unequal number of observations among graft combination × block combinations. Samples were collected 18 days after grafting. Images of the adaxial leaf surface were acquired using a rear-facing wide-angle camera equipped with a 50-megapixel image sensor, an f/1.68 aperture lens and optical image stabilization. Images were captured under standardized lighting conditions using a light box. Leaf abnormalities (edema, damage, leaf thinning, and hyperaccumulation of anthocyanins) on the terminal leaflet of the third true leaf were manually segmented, and the percentage of total leaf area affected was quantified from pixel area measurements. Statistical analyses accounted for the blocking structure of the experiment by fitting a linear model with graft combination and tray included as fixed effects (Edema (%) ∼ Graft combination + Tray). The effect of graft combination was evaluated using a Type II analysis of variance (ANOVA). Model assumptions were assessed by inspection of residual-versus-fitted and normal Q–Q plots. Estimated marginal means were calculated for each graft combination from the fitted model, with 95% confidence intervals. Pairwise comparisons among graft combinations were performed using Tukey-adjusted estimated marginal means to account for multiple comparisons. Statistical analyses were performed in R using the emmeans^118^, car^119^, multcomp^120^, and tidyverse^121^ packages.

### *Slentire* graft-based mutant rescue

Tomatoes (*Solanum lycopersicum* entire mutant line LA2922 and wild-type Alicia Craig) were obtained from the Tomato Genetics Resource Center (TGRC; https://tgrc.ucdavis.edu/). Seeds were surface-sterilized as described above, germinated for 72 h in darkness and then 72 h under long-day conditions, and transplanted into Lambert LM-111 soil. Seedlings were grown for 4 weeks under 16:8 h light:dark conditions (500–800 µmol m⁻² s⁻¹) in a chamber maintained at 23°C and 60% relative humidity.

Seedlings with similar stem diameters were joined by hypocotyl grafting below the cotyledons as previously described, except that unions were secured with 1.5-mm silicone-top grafting clips (Johnny’s Selected Seeds, Albion, ME, USA) rather than custom grafting tubes^10^. Plants were then bottom-watered, covered with plastic domes, and placed beneath shade cloth for 3 days. Two weeks after grafting, all plants were defoliated (removal of all visible emerged leaves). Samples were collected 53 days after grafting from four graft combinations: wild-type/wild-type (AC/AC), wild-type/*entire* (AC/*entire*), *entire*/wild-type (*entire*/AC), and *entire/entire*.

Leaves were scanned on a flatbed scanner, if needed leaves were manually dissected along the midrib prior to scanning. Lamina and midrib tissue were hand-segmented from the scans (black pixels as lamina, red as midrib, then digitally segmented by RGB thresholds. Using a custom Python pipeline, midrib centerlines were extracted by skeletonization and path reconstruction, followed by spline smoothing. Each leaf was divided into two pieces along the midrib without further dissection if not already dissected by hand, and each piece was analyzed independently; pieces were never recombined. For each lamina piece, a constrained convex hull was built to account for the midrib boundary and prevent the hull from crossing the midrib-associated clipping region. Solidity was then calculated for each piece as the ratio of segmented lamina area to constrained convex hull area.

Statistical analyses were performed in R using the tidyverse^121^, lme4^122^, lmerTest^123^, emmeans^118^, and multcompView^116^ packages. Solidity was calculated from lamina area and constrained hull area measurements. Solidity was analyzed at both the individual-piece and plant levels.

To test whether leaf developmental order after defoliation influenced solidity and the interpretation of graft-combination effects, we treated leaf order as a continuous variable. Linear mixed-effects models with graft combination, leaf order, and their interaction as fixed effects, and plant identity as a random effect, were compared with and without the interaction using likelihood-ratio tests. The interaction was significant (χ² = 25.45, df = 3, P = 1.24 × 10⁻⁵), indicating that the relationship between leaf order and solidity differed among graft combinations. Given this interaction, and because later leaf positions were sampled from progressively fewer plants, we repeated the analyses restricted to the first four leaves per plant. This window provides a consistent developmental comparison of early leaf rescue and retains multiple leaves from each plant.

For the all-leaves and first-four-leaves analyses, we used linear mixed-effects models with graft combination as a fixed effect and plant identity and leaf nested within-plant as random effects, accounting for plant- and leaf-level variation. For plant-level analyses, solidity was averaged across pieces per plant and analyzed with linear models with graft combination as a fixed effect. Overall graft-combination effects were tested by ANOVA. Estimated marginal means were calculated for each graft combination, and pairwise comparisons used Tukey-adjusted tests. Statistical significance was defined as P < 0.05.

### Amplicon Sequencing

Shoot apexes and the first visible emerging leaf were flash frozen with liquid nitrogen from plants used for analysis of *Slagp1* graft-based mutant rescue and stored at −80°C until RNA extraction. Frozen tissue was ground to a fine powder in liquid nitrogen, and total RNA was extracted using the RNeasy Plant Mini Kit (Qiagen) according to the manufacturer’s instructions. Reverse transcription was performed with the QuantiTect Reverse Transcription Kit (Qiagen cat. 205311) according to the manufacturer’s instructions. PCR amplicons were generated using *SlAGP1* locus-specific primers (Fwd: GGCTCTCTCACATCCTATGACA; Rev: GCTACACTTCCAATAATTGCTACC) from cDNA. A region spanning 97% (444 bp) of the target transcript was amplified. PCR products were purified using the ExoSAP-IT Express kit according to the manufacturer’s instructions and submitted to Plasmidsaurus (Eugene, OR, USA) for Amplicon Sequencing. Sequencing libraries were prepared by the service provider and sequenced using Oxford Nanopore Technologies instrumentation following standard protocols. Raw sequencing reads were analyzed using a custom Bash pipeline. Reads were aligned to an *SlAGP1* reference sequence using minimap2^124^ (v2.30) with the map-hifi preset. Reads with mapping quality ≥30 were retained for analysis. Reads containing the diagnostic wild-type (WT) or knockout (KO) *SlAGP1* sequences spanning the 11-bp deletion were identified by exact sequence matching. Both the forward and reverse-complement sequences were queried. Reads containing the WT diagnostic sequence were classified as WT, while reads containing the KO diagnostic sequence were classified as KO. WT and KO read counts were summed across forward and reverse-complement matches.

### Bioinformatic analyses

#### GENESPACE for riparian plots and syntenic orthology

Genome assemblies and annotations for BARI06 and M82 were parsed using the GENESPACE R package (v1.3.1)^68^ to ensure consistent gene identifiers between GFF3 annotation files, BED-formatted coordinates, and peptide FASTA sequences, with duplicates and non-amino-acid entries removed. Synteny-constrained orthogroups were inferred using GENESPACE^68^ in combination with MCScanX^125^ for collinear block detection (≥5 genes, 25-gene radius) and OrthoFinder (v2.5.4)^69^ for orthogroup assignment, with over-dispersed orthogroups and small chromosomes flagged and excluded. All-by-all protein comparisons were used to identify syntenic anchors, and syntenic blocks were phased relative to reference chromosomes. Pan-genome annotations were constructed across the two genomes, syntenic positions interpolated, and riparian plots generated to visualize gene order and structural variation.

#### Four-fold degenerate divergence calculation

Four-fold degenerate (4D) sites were identified in the tomato M82 reference genome^126^ using the annotated coding sequences and a codon table specifying four-fold degenerate codons. For each coding sequence, the third nucleotide of codons belonging to four-fold degenerate codon families was designated as a 4D site. Sites overlapping another coding sequence in which the corresponding position was not four-fold degenerate were excluded, ensuring that retained positions were consistently four-fold degenerate across overlapping annotations. To estimate sequence divergence between tomato and eggplant, the tomato M82 coding sequences were aligned to the eggplant BARI06 genome (PRJNA764236) using AnchorWave^67^. The resulting whole-genome alignment was generated in MAF format and converted to GVCF format using the TASSEL^127^ MAFToGVCFPlugin, with tomato M82 as the reference genome. The resulting GVCF was subsequently converted to a VCF representation using ‘break_blocks’. The VCF was then filtered using VCFtools^128^ to retain only positions corresponding to the previously identified tomato 4D sites. A total of 3,251,392 four-fold degenerate sites were retained after filtering. Of these, 561,536 sites differed between the tomato and eggplant sequences, while 2,689,856 were identical. Four-fold-degenerate-site divergence was calculated as the proportion of retained 4D sites showing a nucleotide difference between the two genomes. Thus, divergence between tomato and eggplant at four-fold degenerate sites was estimated at approximately 0.173 (17.3%) (which can be compared to the <1% nucleotide diversity in noncoding DNA observed between *Arabidopsis thaliana* ecotypes^129–133^). The high genetic diversity at fourfold degenerate sites suggests the presence of species-specific variations that should be detectable through RNA-derived SNPs.

#### RNA Sequencing Data Preprocessing and Genome Mapping for Global Transcriptome Analysis (Illumina data)

Adapter trimming and quality filtering were performed using fastp^134^ (v0.23.4) on raw paired-end RNA sequencing reads (--detect_adapter_for_pe), and unpaired reads generated during trimming were discarded. Ribosomal RNA reads were removed using SortMeRNA^135^ (v4.3) against the smr_v4.3 sensitive database. Remaining non-rRNA reads were taxonomically classified using Kraken2^136^ (v2.1.6) with the standard Kraken2 database, and reads assigned to human (Homo sapiens; taxid 9606), bacterial (taxid 2), or viral (taxid 10239) taxa were excluded using KrakenTools (extract_kraken_reads.py). Filtered paired-end reads were then aligned independently to three reference genomes using STAR^137^ (v2.7.11b): *Solanum lycopersicum* (tomato; M82 genome assembly^138^), *Solanum melongena* (eggplant; BARI06 genome assembly, PRJNA764236), and a composite “Eggmato” reference genome comprising concatenated tomato and eggplant genome sequences. Gene-level read counts were generated using the --quantMode GeneCounts option in STAR^137^. Individual sample count tables were merged using unstranded gene counts.

#### Weighted Gene Co-expression Network Analysis (Illumina data)

We used WGCNA^139^ in R^140^ version 4.4.2 to construct co-expression networks, using read counts of genes. For homograft networks, read counts were obtained from alignment against a single reference genome (either tomato or eggplant), and for heterograft networks, read counts from alignment against a concatenated genome (eggplant+tomato) were used. The samples were divided into four graft combinations - tomato/tomato (TT), eggplant/eggplant (EE), tomato/eggplant (TE) and eggplant/tomato (ET), and further separated based on the source tissue, i.e., samples taken from either the rootstock (R) or the scion (S), resulting in eight co-expression networks in total. Before constructing each network, low-count genes are removed using cutoff of *min_exp=10* in the *remove_nonexp* function ^141^, and outlier samples were filtered out based on hierarchical clustering ^139^ of each subset of samples.

To determine the best soft-threshold power (b), we performed network topology analysis using the “signed hybrid” network in the *pickSoftThreshold* function, according to the scale-free topology criteria. Soft-threshold power was computed for each network for performing WGCNA: tomato/tomato root (b = 6), tomato/tomato shoot (b = 8), eggplant/eggplant root (b = 5), eggplant/eggplant shoot (b = 6), eggplant/tomato root (b = 7), eggplant/tomato shoot (b = 7), tomato/eggplant root (b = 6) and tomato/eggplant shoot (b = 7). The WGCNA package constructed a weighted adjacency matrix using the selected soft-threshold power to provide continuous connection strength ([0, 1]). The co-expression matrix and the topological overlap matrix (TOM) were then used to assess the interconnectedness of two genes by the degree of their shared neighbors across the global network. For each dataset, modules were computationally detected using *deepSplit* = 2, *maxPOutliers =* 0.04 and *mergeCutHeight* = 0.2 parameters. The module eigengene (ME) is the first principal component of a given module. To find the most significant associations, we computed the module membership (MM) and the correlation with the traits, and found modules significantly correlated with diurnal pattern (|*r*| > 0.7, padj < 0.05) in each network.

To identify conserved co-expression relationships across graft combinations, pairwise module overlap analysis was performed between all network pairs within each tissue supergroup (eggplant-derived tissue networks: tomato/eggplant root, eggplant/tomato shoot, eggplant/eggplant root, eggplant/eggplant shoot; tomato-derived tissue networks: tomato/eggplant shoot, eggplant/tomato root, tomato/tomato root, tomato/tomato shoot). For each pair of networks, the analysis was restricted to genes present in both networks, excluding genes assigned to the grey (unassigned) module. The number of overlapping genes between every possible module pair across the networks was calculated. All pairwise comparisons within each supergroup were performed using the *combn* function in R, resulting in six unique network pairs per supergroup.

#### Differential Expression Analysis (Illumina data)

We performed pairwise differential gene expression analysis using raw gene-level count data for eggplant and tomato reference transcripts. Samples corresponding to eggplant tissue (eggplant/eggplant shoot, eggplant/eggplant root, eggplant/tomato shoot, tomato/eggplant root) from eggplant reference counts table are retained for the analysis. Similarly, samples corresponding to tomato tissue (tomato/tomato shoot, tomato/tomato root, tomato/eggplant shoot, eggplant/tomato root) from the tomato reference counts table are selected for performing homograft vs. heterograft comparison for each time point.

Lowly expressed genes were removed prior to normalization using a median-expression filter (minimum expression threshold = 10). Filtered counts were assembled into *DGEList* object^142^, with samples assigned to experimental groups defined by graft type, tissue, and timepoint metadata. Library sizes were normalized using the trimmed mean of M-values (TMM) method (*calcNormsFactors*). Differential expression analysis was performed with DESeq2^143^. Filtered counts matrices were used to construct *DESeqDataSet* object with group-only, no-intercept design (∼ *0 + group*), allowing direct extraction of pairwise contrasts between two experimental groups. The standard DESeq2 pipeline was applied via *DESeq* function, comprising estimation of size factors, gene-wise and shrunken dispersion estimates, and negative binomial generalized linear fitting with Wald significant testing. For each pairwise comparison, results were extracted using *results* function^143^ with the corresponding contrast vector. Genes were considered differentially expressed if they had an adjusted p-value < 0.15 and a standard error of the log2 fold-change estimate (lfcSE) < 1, the latter threshold applied to exclude extreme uncertain estimates. Genes with absolute log2 fold-change (LFC) > 1 were selected as significantly differentially expressed genes.

To identify genes showing graft-type specific temporal expression patterns in homograft and heterograft samples, *DESeqDataSet* object was constructed for eggplant/eggplant shoot, eggplant/eggplant root, eggplant/tomato shoot, tomato/eggplant root using eggplant reference counts data, and tomato/tomato shoot, tomato/tomato root, tomato/eggplant shoot, eggplant/tomato root using tomato reference counts data, with a full model including graft type, timepoint, and their interaction (∼ *GraftType* + *TimePoint48Hrs* + *GraftType*:*TimePoint48Hrs*). The reference levels for *GraftType* and *TimePoint48Hrs* were set to “eggplant/eggplant or tomato/tomato” and “6PM Day 1”, respectively, corresponding to the homograft control and the earliest timepoint.

Differential expression associated with a graft-type-specific response over time was tested using a likelihood ratio test (LRT) in DESeq2^143^, comparing a full interaction model against a reduced model omitting the *GraftType:TimePoint48Hrs* interaction term (reduced = ∼ *GraftType* + *TimePoint48Hrs*). Genes with significant graft-type-by-time interaction were identified using an adjusted p-value (Benjamini-Hochberg FDR) cutoff of 0.05.

#### RNA Sequencing Data Preprocessing for mobile RNA analysis

Before mapping, raw sequencing reads were trimmed by removing adapter sequences, low quality sequences, and short-read length sequences after clipping using fastp^134^ v0.23.4 with parameters [--length_required 100]^134^. The quality of raw reads and trimmed reads were checked by fastQC^144^ software v0.11.5.

#### Computational prediction of mobile RNA candidates based on unique sequence alignment (exclusive alignment)

To identify genomic regions in which sequence similarity between tomato and eggplant could prevent reliable species-specific assignment of RNA-sequencing reads, we used two complementary approaches: (i) an in silico sliding-window sequence-similarity analysis and (ii) an empirical assessment of cross-mapping using homograft controls. Coding sequences (CDSs) from each species were segmented into overlapping 100-bp windows using a 1-bp step size, generating exhaustive coverage across transcript sequences. Windows derived from tomato CDSs were aligned to the eggplant genome, and eggplant CDS windows were aligned to the tomato genome, using Bowtie^145^ under exact-match conditions (0 mismatches). Genomic regions in the graft-partner genome receiving exact matches from these windows were recorded as regions of high sequence similarity and were considered potentially susceptible to cross-species misalignment.

Raw paired-end RNA-sequencing reads were quality filtered using fastp^134^ (v0.23.4), and reads shorter than 100 bp after trimming were discarded (‘--length_required 100’). The tomato reference genome^138^ and eggplant reference genome (BARI06 v1.0; Frank Lab internal assembly, PRJNA764236) were concatenated to generate a combined reference genome containing both species. To identify alignment parameters that minimized species-level cross-mapping, multiple HISAT2^146^ parameterizations were evaluated, including end-to-end alignment, disabled soft clipping, increased mismatch penalties, and single-best-hit filtering. Based on these assessments, reads were aligned using elevated mismatch penalties and no soft clipping (‘--mp 6,2 --no-softclip’). Secondary alignments were subsequently removed using SAMtools^147^ (‘-F 0x100’), retaining only primary alignments for downstream analyses.

To empirically identify genomic regions susceptible to ambiguous cross-species mapping, sequencing data from tomato/tomato and eggplant/eggplant homograft controls were processed using the same read-filtering and alignment procedures. Reads originating from tomato/tomato homografts that mapped to the eggplant genome, and reads from eggplant/eggplant homografts that mapped to the tomato genome, were used to identify genomic positions exhibiting background cross-mapping under the exclusive-alignment framework. Genomic regions identified either by the sliding-window sequence-similarity analysis or by cross-mapping of homograft-derived reads were classified as exclusive-alignment unresolvable regions, representing sequence space with insufficient discriminatory power for reliable species assignment (**Figure 2**). Conversely, regions not identified by either approach were classified as exclusive-alignment resolvable regions, where species-specific assignment could be made with greater confidence.

Only reads mapping outside exclusive-alignment unresolvable regions were retained for downstream inference of mobile RNA candidates. This filtering restricted mobility calls to genomic regions with greater mapping specificity and minimized background arising from conserved or repetitive sequences. Gene-level quantification was performed using featureCounts^148^ (Subread v2.1.1).

The combination of sequence-similarity prediction and homograft-derived cross-mapping provided a data-informed framework for distinguishing genomic regions unsuitable for mobile RNA inference from regions in which cross-species transcript movement could be assessed with greater confidence (**Figure 2**). In particular, homograft-derived cross-mapping provided an empirical measure of background alignment under the same conditions used for mobility detection, thereby complementing the in silico sequence-similarity analysis.

As an additional assessment of background cross-mapping, the mean depth of positions mapped from the 72 tomato/tomato homograft libraries to the eggplant genome was 39.28, whereas the mean depth of positions mapped from the 57 eggplant/eggplant homograft libraries to the tomato genome was 44.82. These measurements characterize the level of background cross-mapping observed under the exclusive-alignment framework and provide additional support for the identification of regions with sufficient sequence discrimination for downstream mobile RNA analysis.

#### Computational prediction of mobile RNA candidates based on RNA-derived SNPs (SNP likelihood)

The stringent read-mapping and filtering criteria used in the exclusive-alignment approach can exclude genomic regions with high interspecific sequence similarity as well as regions containing substantial species-specific variation (**Figure 2E**). Although previous studies have used individual RNA-derived SNPs to infer transcript identity and mobility^12,15,22^, SNP-based approaches can be limited by sequencing depth and the quality and distribution of individual variant sites^56,58^. To complement the exclusive-alignment approach, we therefore developed a likelihood-based method that uses the co-occurrence of multiple SNPs within individual reads or read pairs to infer transcript species identity. This approach was performed in parallel with exclusive alignment to maximize the use of species-differentiating sequence information (**Figure 2D**).

Raw paired-end RNA-sequencing reads were quality filtered using fastp^134^ (v0.23.4), and reads shorter than 100 bp after trimming were discarded (--length_required 100). The tomato reference genome^138^ and eggplant reference genome (BARI06 v1.0; Frank Lab internal assembly) were indexed independently using HISAT2^146^. Filtered paired-end reads were aligned separately to each reference genome using HISAT2^146^ with default splice-aware alignment parameters. PCR duplicates were identified and marked using GATK^149^ MarkDuplicates, and duplicate metrics were recorded for each sample. Because RNA-sequencing alignments contain intron-spanning reads represented by N operators in the CIGAR string, GATK SplitNCigarReads was applied to the alignments prior to variant analysis. Secondary alignments were removed using SAMtools^147^ (-F 0x100), retaining only primary alignments for downstream analyses.

Species-informative SNPs were identified independently from tomato/tomato and eggplant/eggplant homograft alignments using GATK^149^ HaplotypeCaller. A sequence dictionary for each reference genome was generated using GATK^149^ CreateSequenceDictionary prior to variant calling. High-quality homozygous SNPs characteristic of each species were retained and used to construct a pseudo-phased SNP reference. SNPs identified from tomato/tomato samples were assigned a phased genotype of 0|1, whereas SNPs identified from eggplant/eggplant samples were assigned a phased genotype of 1|0. The resulting variants were merged and sorted using BCFtools^150^ and indexed using Tabix^151^ to generate a pseudo-phased SNP reference panel for haplotype-aware species assignment.

Because the RNA-derived SNPs were identified from homozygous genomic backgrounds rather than experimentally phased diploid haplotypes, species-specific homozygous SNPs were represented as heterozygous phased markers distinguishing two artificial, species-associated haplotypes. For example, a homozygous SNP identified from tomato/tomato reads mapped to the eggplant reference was encoded as a heterozygous variant in which one allele supported the tomato-associated haplotype and the alternative allele represented the eggplant-associated haplotype. The reciprocal configuration was applied to eggplant-specific SNPs. This pseudo-phased representation enabled haplotype-based species assignment in the absence of true chromosome-level phasing.

The pseudo-phased SNP reference was subsequently used to assign reads to species-associated haplotypes using WhatsHap^73^. Haplotype tagging was performed with the haplotag function using the appropriate reference genome and pseudo-phased VCF as input. WhatsHap^73^ evaluates the likelihood that the observed alleles across informative variant sites are consistent with each phased haplotype, allowing multiple SNPs spanned by an individual read or paired-end fragment to contribute jointly to species assignment^73^. Thus, rather than evaluating SNPs independently, the approach integrates the combined sequence evidence across informative sites within each read pair. Tagged reads were subsequently separated into haplotype-specific BAM files using whatshap split^73^.

To identify genomic regions in which SNP-based species assignment could not be performed reliably, we used complementary *in silico* and biological validation datasets. For the *in silico* assessment, synthetic paired-end reads were generated using ART^152^ (version 2016.06.05). Coding sequences from the tomato transcriptome^138^ (SollycM82 genes v1.1.1 CDS) and the eggplant annotation (**Supplemental Data 6**) were used as templates. Reads were simulated using the HiSeq 2500 error profile (-ss HS25) at read lengths ranging from 100 to 151 bp, with 20× coverage, paired-end sequencing, a mean fragment size of 200 bp, and a fragment-size standard deviation of 10 bp^152^. Separate synthetic datasets were generated from tomato and eggplant reference sequences at each read length. Synthetic reads were then processed and assigned to species using the same SNP-likelihood framework described above.

In parallel, homograft-derived reads were used to empirically assess species-assignment accuracy under biological sequencing conditions. For both synthetic datasets and homograft controls, genomic positions were recorded when reads were assigned to the opposite species of origin—for example, tomato synthetic reads or tomato/tomato homograft reads classified as eggplant-derived, and vice versa. Genomic positions identified by either the *in silico* simulations or homograft controls as producing incorrect species assignments were designated SNP-likelihood unresolvable regions. These regions represent sequence space in which the available RNA-derived SNP information was insufficient to reliably distinguish transcript species.

Reads from heterograft and homograft samples that mapped entirely within SNP-likelihood unresolvable regions were excluded from subsequent analyses. Consequently, mobile RNA candidate identification using the SNP-likelihood approach was restricted to genomic regions in which species assignment could be performed with sufficient confidence based on the combined evidence from RNA-derived species-specific SNPs. The SNP-likelihood and exclusive-alignment approaches were therefore used as complementary strategies, with the former leveraging species-specific variation and the latter restricting inference to regions with sufficient sequence-level discrimination (**Figure 2D–E**).

#### Long-read mapping and counts matrix

Because untranslated regions (UTRs) were not annotated in the reference genomes of tomato^138^ (*Solanum lycopersicum* cv. M82) or eggplant (*Solanum melongena* cv. BARI06, PRJNA764236) additional reference sequences were generated by extending each annotated CDS by 1 kb in both the upstream and downstream genomic directions. These flanking sequences were included to provide additional sequence context for transcript alignment and were not assumed to represent annotated UTRs. This reference sequence was indexed using pbmm2^124^ index prior to alignment. To identify the genomic origin of transcripts and distinguish reads derived from the tomato and eggplant genomes, HiFi sequencing reads were aligned using pbmm2^124^ with --sort, --unmapped, and --bam-index BAI, using *k* = 19, *w* = 19, *u*, *o* = 6, *O* = 26, *e* = 2, *E* = 1, *A* = 1, *B* = 4, *z* = 400, *Z* = 50, *r* = 2000, and *g* = 5000. Resulting BAM files were sorted and indexed for downstream analyses.

To obtain a set of primary sequencing alignments, the original sample BAM files were filtered using samtools^147^ to remove secondary alignments (SAM flag 256) and supplementary alignments (SAM flag 2048). The resulting primary-alignment BAM files were indexed using samtools and used for downstream analyses. Gene-level read counts were generated using featureCounts^148^ from the Subread package (v2.1.1). Counts were generated from the sample BAM files using the -L option to accommodate long-read alignments.

The combined-reference alignment strategy was used to evaluate transcript origin based on the relative alignment of individual long-reads to homologous tomato and eggplant sequences. The inclusion of extended genomic sequence surrounding annotated CDSs provided additional sequence information for distinguishing highly similar transcripts when coding regions alone did not contain sufficient species-specific sequence variation.

#### Visualization of consistency of noise in Illumina methods

Plots were generated using a custom Python 3 script using pandas^153^ and matplotlib^154^ to visualize depth and consistency of both noise prior to post-alignment filtering and post-filtering mobile transcript reads. Per-base coverage for homografts mis-mapping to the alternative genome and mobile reads were exported as chromosome-specific TSV files containing genomic position, total read depth across all samples, and the number of samples with coverage at each position. Scatterplots were drawn with genomic position on the x-axis and total depth on the y-axis (log-scaled). Points were colored by the fraction of samples supporting coverage at each position, calculated as the number of samples with a read at that site divided by the maximum number of samples, allowing direct comparison between tracks. Global maxima for depth and sample count were computed across input files to standardize normalization and axis scaling.

#### Comparison of Source and Mobile Transcript Abundance in Illumina Exclusive Alignment

To compare transcript abundance between source and mobile tissues, gene counts were pulled from expression matrices before and after filtering required for mobile transcript identification. A modified transcript-per-million (TPM) metric was calculated by normalizing read counts to transcript length to obtain reads per kilobase (RPK), and scaling RPK values by the total number of mapped reads in the corresponding unfiltered sequencing library, unlike conventional TPM normalization, which rescales expression relative to the summed RPK values within each sample. This normalization enabled direct comparison between filtered mobile-transcript datasets and their corresponding source-tissue libraries while preserving differences in sequencing depth among samples. Genes identified as mobile in the high-confidence mobility dataset were grouped into individual gene–sample pairs. Source-tissue TPM values for the same gene were then matched using the same grafting time point and biological replicate. Only reciprocal source–mobile tissue pairs (source-to-recipient or recipient-to-source) were retained for downstream analyses. To evaluate overall expression patterns independent of individual sampling events, TPM values were averaged across all matched source–mobile pairs for each gene. Mean source TPM and mean mobile TPM were calculated using all available paired observations for a given gene. Genes lacking expression in either compartment were excluded from the analysis. The relationship between source and mobile transcript abundance was visualized using ggplot2^113,155^ and log10-transformed scatter plots, with mean source TPM plotted against mean mobile TPM. A one-to-one reference line (y = x) was included to indicate equal expression between source and mobile tissues. Genes were classified according to whether their average mobile TPM exceeded, equaled, or was lower than their average source TPM. Point size was scaled according to the number of paired observations contributing to each gene-level average.

#### Motif discovery and enrichment analysis

RNA motif discovery was performed using the MEME Suite^156^ (v5.5.2) executed locally. High-confidence coding sequences were used as the test dataset, while all CDS within the transcriptome was used as the background control dataset. To account for nucleotide composition bias, a second-order Markov background model was generated from the background transcriptome sequences using fasta-get-markov with RNA settings and pseudocount smoothing enabled (-rna -m 2 -pseudo 1). This background model was used for all downstream motif analyses.

De novo motif discovery was conducted using STREME^156^. STREME^156^ was run in RNA mode using motif widths of 6–15 nucleotides, centered motif alignment, and a second-order Markov model (--minw 6 --maxw 15 --align center --order 2). Enriched motifs were identified by comparing the foreground coding sequences against the background transcriptome sequences. Motif significance was assessed using E-values, with motifs retained at an E-value threshold of 0.05 (--evalue --thresh 0.05).

To assign putative functional annotation to the discovered eggplant motif, STREME-derived motifs were compared to the *Arabidopsis thaliana* RNA-binding protein motif database^74^ using TOMTOM^156^. TOMTOM^156^ similarity searches were performed using Euclidean distance with a minimum motif overlap of 5 nucleotides (-dist ed -min-overlap 5). Statistical significance was evaluated using E-values (default). The top significant match corresponded to the *Arabidopsis thaliana* RNAcompete-derived RBP motif RNCMPT00284 (At_0284) (p = 4.47 × 10⁻², E = 4.47 × 10⁻², q = 4.47 × 10⁻²; overlap = 7 nt; offset = −2; normal orientation).

#### Gene Ontology (GO) Annotation Database Construction & GO Analysis

Gene Ontology annotations were generated for tomato^138^ *(Solanum lycopersicum cv. M82*) and eggplant (*Solanum melongena cv. BARI06,* PRJNA764236 and **Supplemental Data 6**) using protein functional annotation produced by eggNOG-mapper (EMBL)^157^. Protein FASTA files for the tomato M82 genome assembly^138^ and eggplant BARI06 genome assembly (PRJNA764236) were submitted to eggNOG-mapper^157^, with orthology searches restricted to the plant lineage (Viridiplantae) to improve annotation specificity. The resulting annotation output file (.emapper.annotations) was used as the source for GO term assignment.

Custom organism annotation databases (org.Slycopersicum.eg.db and org.Smelongena.eg.db) were generated using the makeOrgPackage() function from the Bioconductor package AnnotationForge^158^. These databases were built using cleaned gene information tables (GID, SYMBOL, GENENAME) and gene-to-GO mapping tables (GID, GO, EVIDENCE). Taxonomic metadata were specified for tomato (tax_id = 4081) and eggplant (tax_id = 4111). The resulting OrgDb packages were installed locally and used for downstream analyses.

GO analysis was performed using the Bioconductor package clusterProfiler^159^ (v4.2) in R. For each species, a gene universe was defined as all annotated genes present in the genome annotation set. Testing was conducted using the enrichGO() function with ontology mode set to “ALL” (Biological Process, Molecular Function, and Cellular Component).

From the high number of ribosomal related terms seen in the long-read sequencing GO, we hypothesized that low-level carryover during mRNA enrichment could have introduced Pol I- or Pol III-derived transcripts. However, comparison of long-read mobile candidates against a tRNAscan-SE^160^ (version 2.0.8) and Rfam^161,162^ (infernal^163^ version 1.1.3) predicted panel of canonical non-polyadenylated RNAs revealed no evidence of contamination from non-poly(A) transcripts.

#### Read coverage analysis

From exclusive alignment, aligned RNA-seq reads were assigned to eggplant gene models using featureCounts^148^ v2.1.1 (Subread package). Read summarization was performed in paired-end mode (-p) with chimeric fragment filtering enabled (-C). To enable downstream gene-resolved coverage profiling, featureCounts was run with BAM output annotation enabled (-R BAM), which writes gene assignment tags directly into the alignment file. Only uniquely assigned reads were used for subsequent coverage analyses.

To quantify gene body coverage profiles, gene models were defined in a BED12 file containing exon block coordinates and strand information. For each gene, exon intervals were parsed and sorted by genomic coordinate, and a concatenated gene body coordinate system was constructed by computing cumulative exon offsets. Total gene length was defined as the sum of exon lengths, enabling projection of read coverage into a continuous coordinate space.

For each sample, gene-assigned BAM files were processed using pysam^147,150,164^ in Python. Alignments were filtered to remove unmapped reads and secondary and supplementary alignments. Only reads marked as successfully assigned by featureCounts were retained, based on BAM assignment tags (XS indicating Assigned and/or YT containing DP), and the gene identifier stored in the XT tag. Reads with ambiguous multi-gene assignments were excluded.

Spliced alignments were handled by extracting aligned genomic blocks from each read (CIGAR-derived exon segments). For each gene, intersections between read alignment blocks and annotated exon intervals were computed. Intersecting segments were projected into the concatenated gene coordinate system and summarized into 100 equally spaced bins spanning 0–100% of gene length. For genes annotated on the negative strand, bin order was reversed to maintain a consistent 5′ to 3′ orientation across all genes. For each gene, bin counts were normalized to the total signal across bins (area under the curve, AUC = 1), producing a gene-level fractional coverage profile.

Gene body coverage matrices were generated for the following groups: unfiltered eggplant/eggplant samples, mobile eggplant transcripts, endogenous eggplant transcripts, and eggplant/eggplant homograft samples. For each sample, strand-corrected gene profiles were aggregated by computing the mean coverage value per bin across all genes. Sample-level mean profiles were further normalized to unit AUC (sum across bins = 1) to enable direct comparison across datasets. Within each sample group, the group-level mean and standard deviation were calculated across biological replicates. RNA degradation patterns were visualized as mean gene body coverage (±1 s.d.) across gene body percentiles (0–100% from 5′ to 3′).

To test whether gene coverage profiles differed among gene-confidence categories, mobile eggplant gene coverage matrices were stratified using gene lists representing high-confidence, medium-confidence, low-confidence, and no-evidence gene sets. For each gene, strand-corrected bin profiles were normalized to unit AUC, and genes with zero total coverage were excluded (i.e., no evidence). All analyses were performed in Python using NumPy^165^, pandas^153^, and matplotlib^154^.

## Supporting information

All Supplemental Figures and Tables

Relevant files from Weighted Gene Coexpression Analysis (WGCNA).

Relevant files from Differential Gene Expression (DGE) analysis.

Relevant files from Differential Gene Expression (DGE) analysis using Likelihood Ratio Test (LRT) time-course results.

Summary of mobility analysis for all genes annotated in eggplant and tomato. This includes endogenous source and mobile expression in TPM.

Motif enrichment in mobile datasets identified with MEMEsuite.

Eggplant gene annotation in fasta format.

## Data Availability

All datasets used for the analyses are publicly available on NCBI SRA under submission ID SUB16286472.

## Code Availability

We used largely available software packages as stated in the Methods. All code and scripts are freely available on GitHub at https://github.com/mheeney/Mobile_RNA

## Acknowledgements

We thank Allison Coomber, Yanã Campos Rizzieri, Brad Nelms, as well as members of the Frank and Roeder Labs for their helpful feedback on this manuscript. We thank Erich Marquard Schwarz and members of the Buckler lab including Ana Berthel, Cinta Romay, Lara Brindisi, Michelle Stitzer, Sheng-Kai Hsu, Johnathan Ojeda, Wei-Yun Lai, Zong-Yan Liu, Henry Dawson, Jingjing Zhai, Charlie Hale, Aimee Schulz, and Beatrice Konadu their feedback on our bioinformatic methodology. We thank the plant care staff at Cornell University, and the University of Delaware Sequencing and Genotyping Center, namely Olga Shevchenko, Erin Bernberg, and Bruce F. Kingham, for PacBio sequencing services. We thank Pacific Biosciences (PacBio), namely Jessica Bowers, Ana Carvalho, Matt Hestand, Elizabeth Tseng, and Jay Morris, for feedback in sequencing requirements and supplying both an Iso-Seq express 2.0 kit and a Kinnex full-length RNA kit for library preparation of long-read RNA sequencing. We thank Dr. Greg Martin for facilitating access to CRISPR knockout lines. We thank mentees Jack Greger, Nat Michaels, Allison Kokal, and Chidrup Mondal for their thoughtful comments and questions throughout the span of research for this manuscript.

## Contributions Statement

M.M.H., M.H.F., and A.H.K.R. conceptualized the project and designed the methodology. M.M.H. conducted the investigation, including grafting, tissue collection, RNA extractions, confocal imaging, the *Slentire* and *Slagp1* graft rescue experiments, seed sterilization, germination, and transplanting for the PacBio experiment, amplicon sequencing, on-target validation of the *Slagp1* allele, PacBio library preparation, and deposition of sequencing data to the SRA. M.M.H. performed most computational and statistical analyses, including genome synteny and orthogroup analysis, four-fold degenerate divergence, Illumina preprocessing and alignment (for both mobility analysis and co-expression networks and differential expression), mobile RNA identification, long-read mapping, read coverage, motif discovery, GO enrichment, and the comparison of source and mobile transcript abundance, and performed data visualization. E.A.B. collected greenhouse phenotyping data (including flowering time, plant height, and leaf morphometrics), seed sterilization, germination, and transplanting for the Illumina experiment, collected tissue for Illumina sequencing, and performed RNA extractions for Illumina sequencing. N.Z. designed the gRNA, created, and initially characterized the SlAGP1 KO line. A.J. assisted M.M.H. in experimentation including *Slagp1* graft rescue characterization and Sanger sequencing of *Slagp1* putative off-targets. S.Y. assisted M.M.H. in *Slagp1* seed bulking and graft rescue characterization. M.R.R. performed differential expression and gene coexpression analysis. A.D.L.N., E.S.B., R.M., A.M., A.H.K.R., and M.H.F. supervised the project. M.M.H. and M.H.F. acquired funding. N.M.A., M.T., M.E., A.D.L.N., E.S.B., R.M., A.M., A.H.K.R., and M.H.F. provided feedback on computational and experimental analyses used throughout the manuscript. M.M.H. wrote the original draft, and all authors reviewed and edited the manuscript.

