## Supplementary material for "Long-read RNA sequencing resolves mobile mRNA identity": All Supplemental Figures and Tables

### Supplemental Information

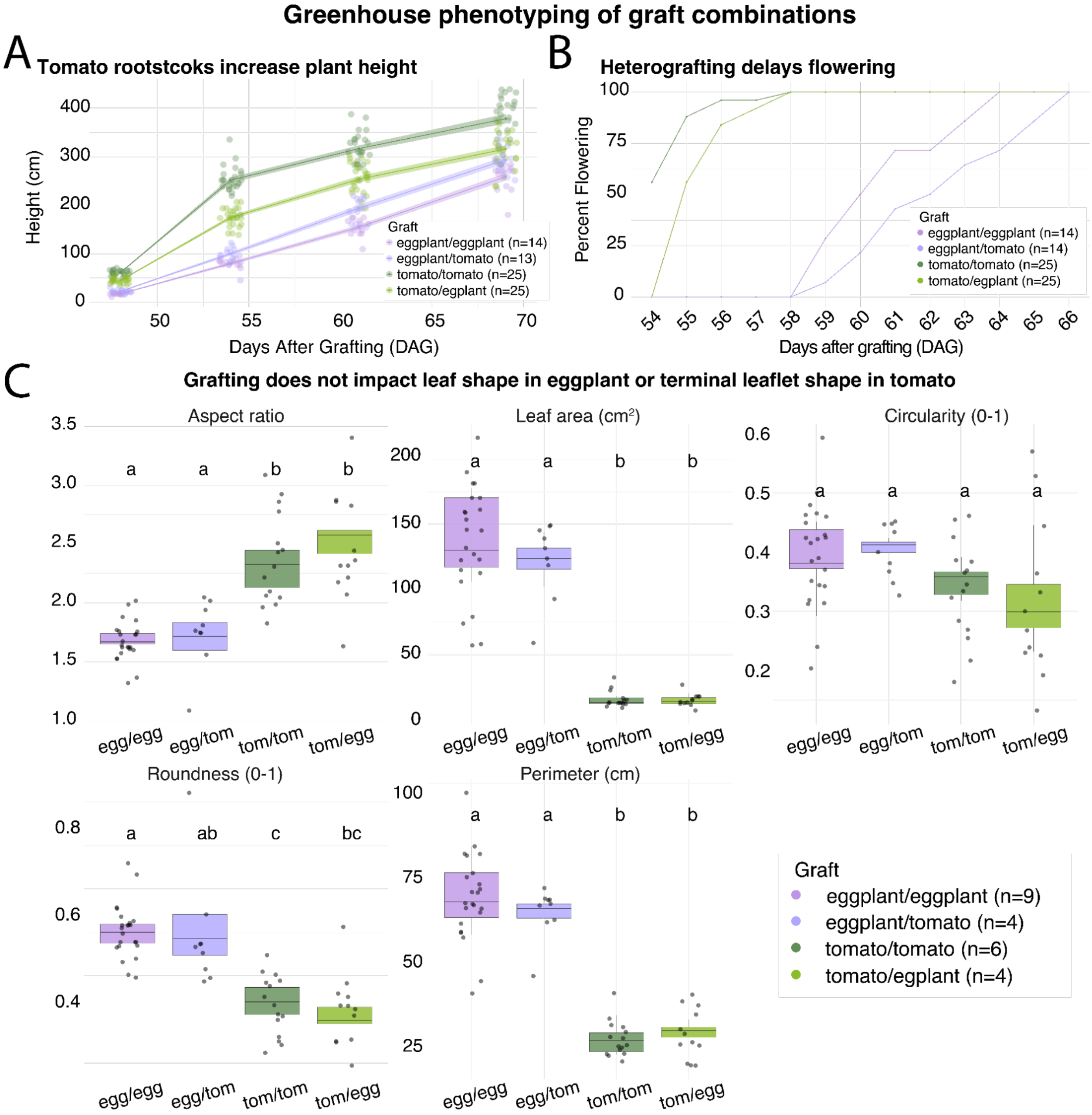



**Supplemental Figure 1.** Interspecies plant grafting has minimal influence on measured phenotypes in greenhouse conditions. **(A)** Tomato rootstocks increased overall plant height. **(B)** Heterografting delayed flowering. **(C)** Leaf shape showed no significant effect on any measured metric (aspect ratio, leaf area, circularity, roundness, and perimeter). For tomatoes, we analyzed terminal leaflets.

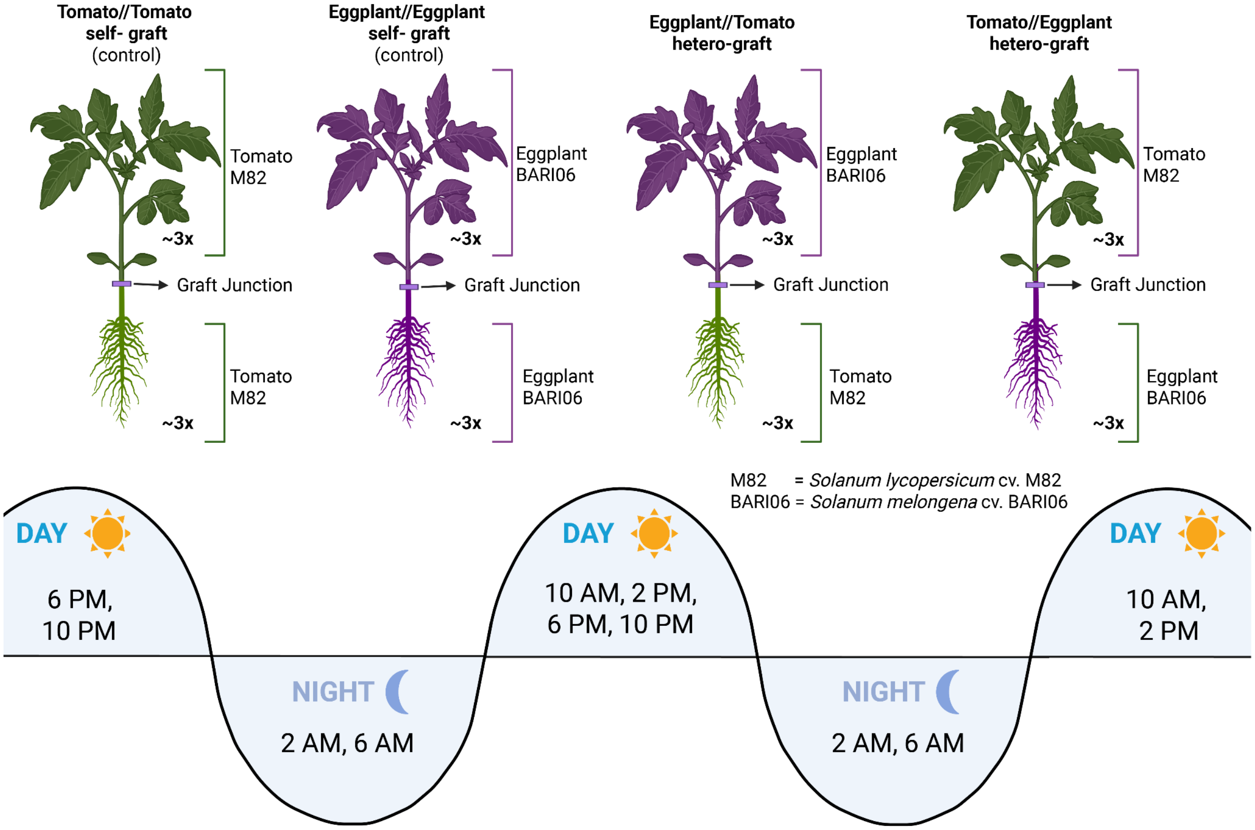


**Supplemental Figure 2.** Sampling design for short-read RNA sequencing over diurnal time. Whole seedling shoots and roots prior to the transition to flowering were collected from healed grafted plants every 4 hours for 48 hours. Lights were on at time points 10 AM, 2 PM, 6 PM, and 10 PM. Lights were off for timepoints 2 AM and 6 AM. We used whole seedling shoots and roots for mRNA extraction. We saved graft junctions to validate vascular connection. Made with Biorender.

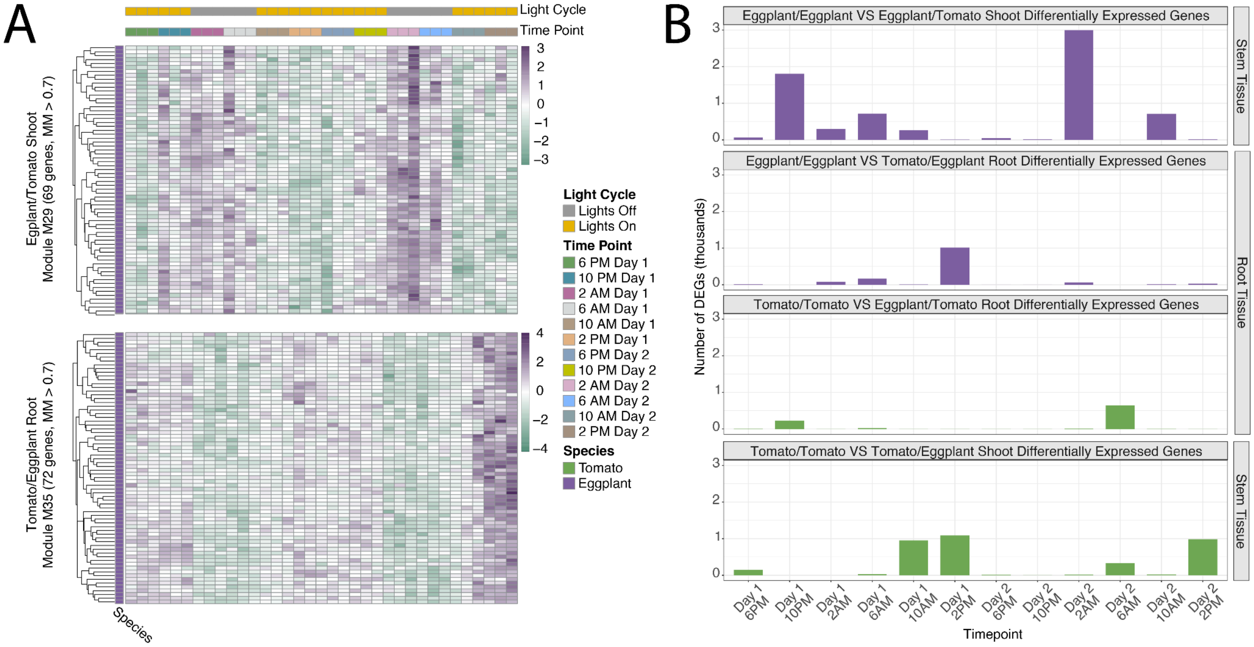


**Supplemental Figure 3.** Global transcriptome analysis reveals a considerable influence from diurnal time and a minimal influence from interspecies grafting on expression profiles. (**A**) We constructed eight co-expression networks for each genotype and tissue: four homografts and four heterografts. Each network identified a different number of modules, specifically: 40 modules in the tomato/tomato root network, ranging from 33 to 3,763; 68 modules in the tomato/tomato shoot network, ranging from 33 to 2,411; 97 modules in the eggplant/eggplant root network, ranging from 30 to 1,127; 59 modules in the eggplant/eggplant shoot network, ranging from 34 to 2,092; 41 modules in the eggplant/tomato root network, ranging from 33 to 3,242; 32 modules in the eggplant/tomato shoot network, ranging from 63 to 2,267; 44 modules in the tomato/eggplant root network, ranging from 32 to 2,756; and 44 modules in the tomato/eggplant shoot network, ranging from 55 to 2,287. (**B**) Bar graph representing the number of differentially expressed genes (DEGs) between homografts and heterografts. Of the 48 differential expression tests, 8 (~16%) of the comparisons have 0 DEGs, 20 (~42%) have [1-20] DEGs, 5 (~10%) have [21-99] DEGs, 11 (~23%) have [100-999] DEGs, and 4 (~8%) have <1000 DEGs. Suggesting a minimal response from heterografting between this scion (shoot) and rootstock combination.

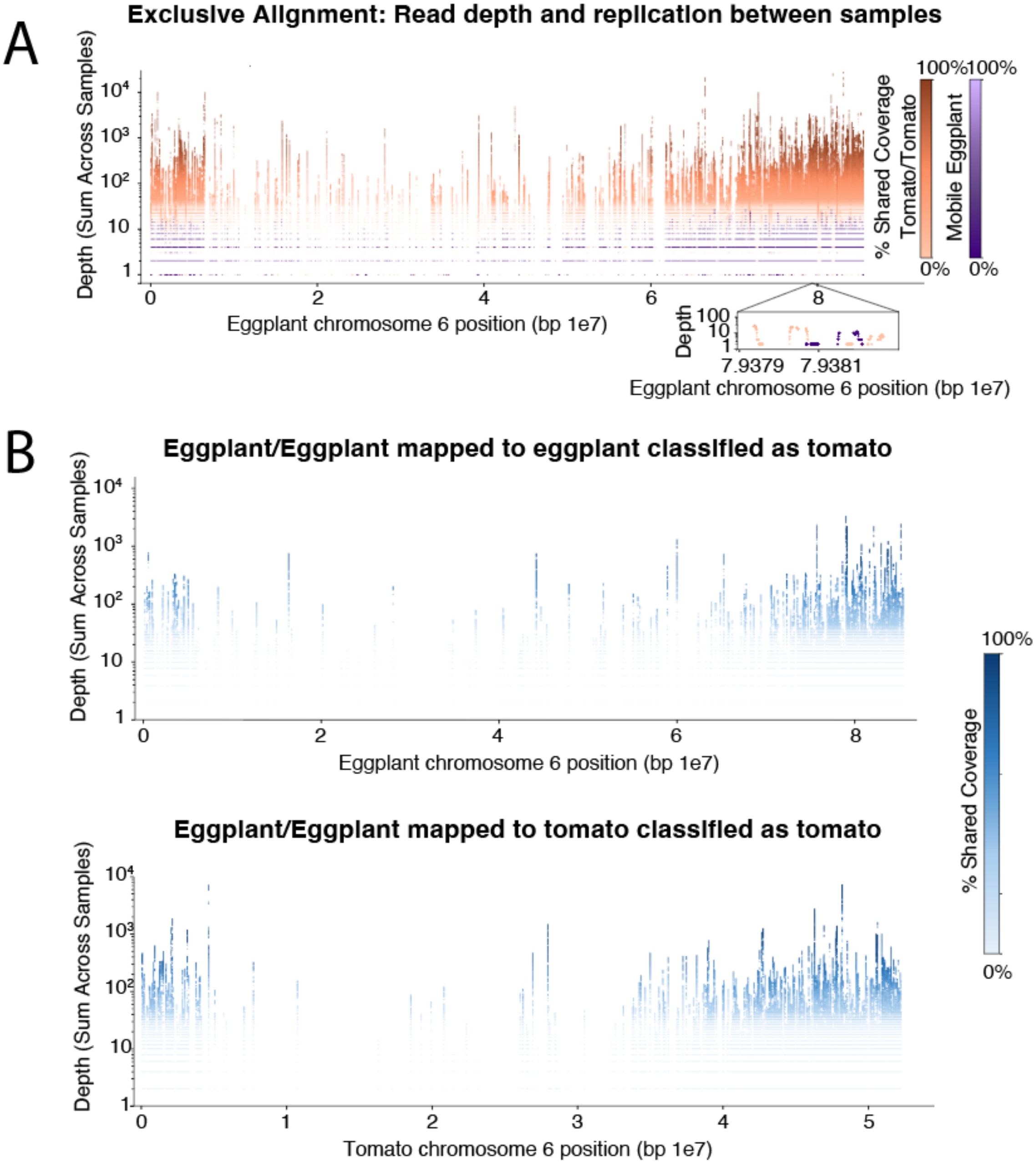


**Supplemental Figure 4.** Replication of errors in bioinformatic assignment of species of origin to Illumina RNA-seq reads. **(A)** Tomato/tomato (scion/rootstock) single-species homograft samples (orange) identify regions in which reads cannot be reliably assigned to species of origin using exclusive alignment, defined as *unresolvable regions*. The strong reproducibility of these unresolvable regions, both within and among samples, shows that assignment ambiguity is a consistent feature of specific genomic regions rather than stochastic noise, supporting post-alignment read filtering to remove these regions. **(B)** Read depth and reproducibility across eggplant/eggplant (scion/rootstock) single-species homograft samples for reads assigned a tomato identity by the SNP-likelihood method. Reads are shown when mapped to eggplant chromosome 6 (upper) or tomato chromosome 6 (lower). The consistent replication of these falsely assigned reads, both within and among samples, demonstrates that false species assignment by the SNP-likelihood method is reproducible and associated with specific genomic regions, further supporting post-alignment filtering as an appropriate strategy for minimizing species-assignment errors.

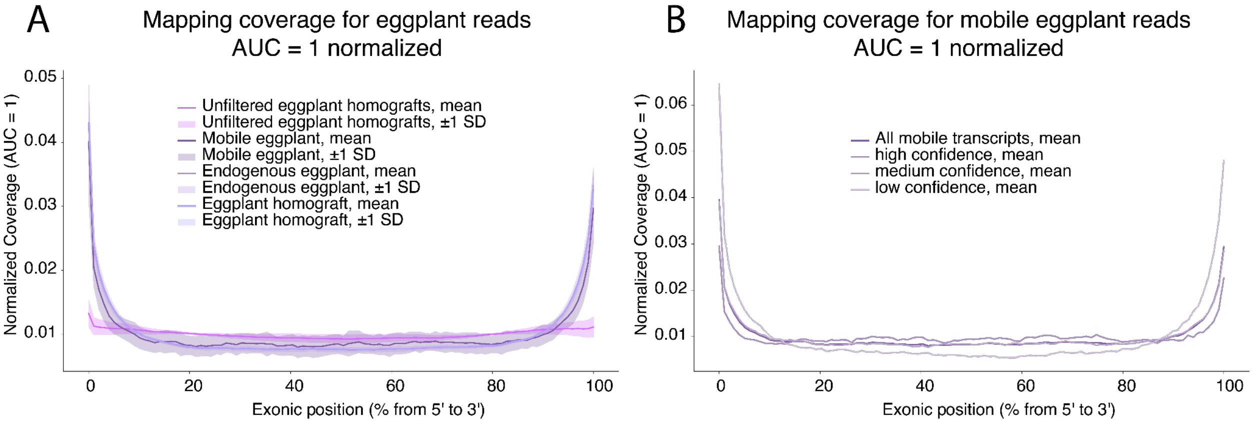


**Supplemental Figure 5**. Examining positional mapping bias in exclusive alignment. (**A**) Exonic mapping coverage for eggplant reads in exclusive alignment from 5’ to 3’. Area under the curve normalized for comparison. Prior to filtering, eggplant homografts display minimal mapping bias with a slight preference for the 5’ end of the transcript. After filtering for reads exclusively in unresolvable regions, mobile eggplant, endogenous eggplant, and eggplant homograft reads all show 5’ and 3’ bias. Indicating higher resolvability of transcript identity from the 5’ and 3’ ends, likely due to the increased sequence divergence found at UTRs. (**B**) Exonic mapping coverage for mobile eggplant reads in exclusive alignment, split by confidence class, from 5’ to 3’. Area under the curve normalized for comparison. All confidence classes show 5’ and 3’ bias. This bias is inversely related to confidence class, with low-confidence reads showing the strongest bias and high-confidence reads the weakest. This bias was not observed in the mapping itself, as unfiltered eggplant homograft reads showed largely uniform coverage, with only a slight enrichment toward the 5′ end. This suggests transcript identity is more resolvable near the 5′ and 3′ ends, consistent with greater sequence divergence in untranslated regions relative to exons. Stratifying mobile eggplant reads by confidence class showed this terminal bias across all confidence classes. Low-confidence reads showed the strongest 5′ and 3′ bias, while high-confidence reads exhibited the weakest bias, indicating an inverse relationship between positional bias and mapping confidence.

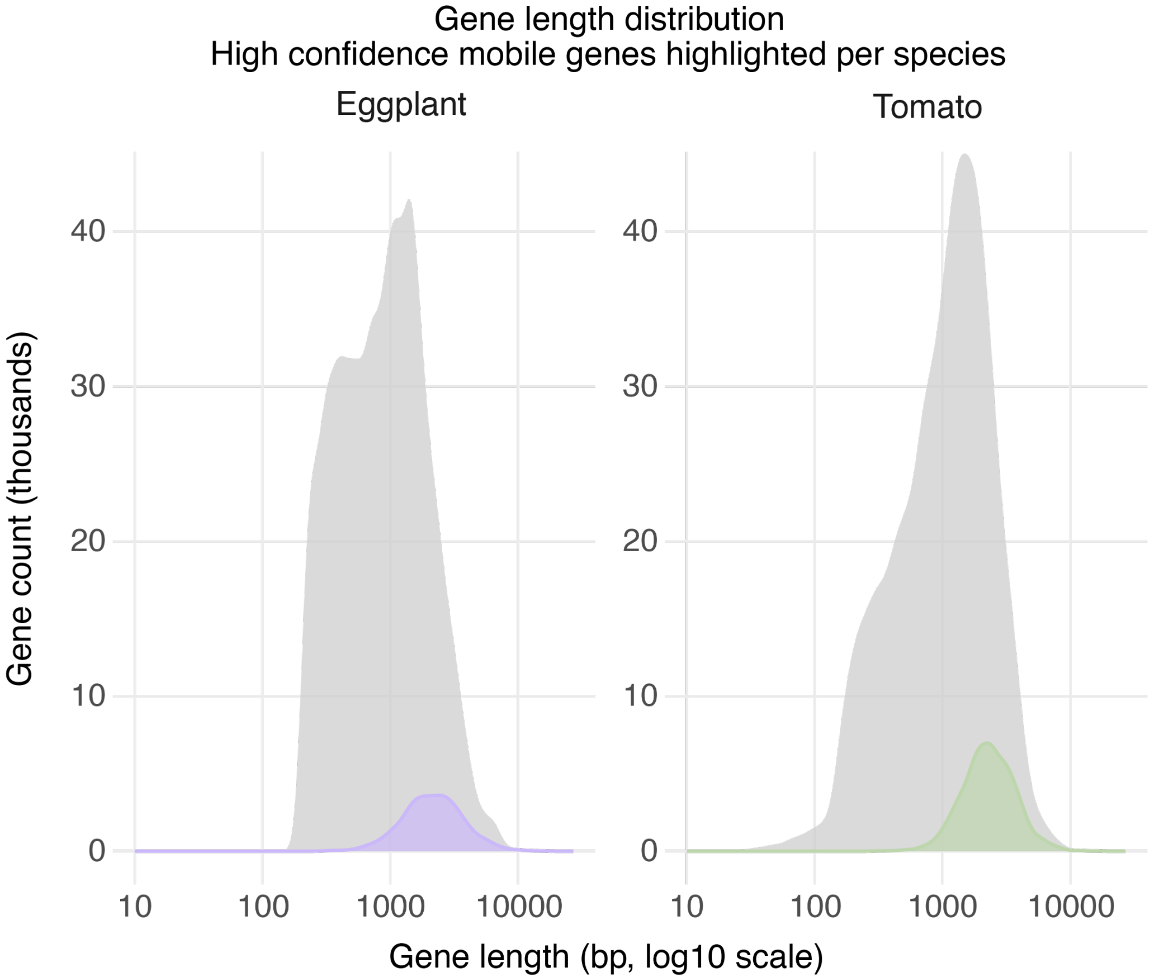


**Supplemental Figure 6.** High-confidence mobile candidates have an average transcript length slightly longer than that of the average transcript in their transcriptome of origin. The average annotated transcript length for eggplant is 1,096 bp, while the average high-confidence mobile RNA length is 2,472 bp. The average transcript length for tomato is 1,255 bp, while the average high-confidence mobile RNA length is 2,564 bp. The Wilcoxon rank-sum test with continuity correction had a p-value $< 2.2e-16$ for both species. This may imply a mechanism of movement beyond diffusion, but may also be due to the increased likelihood of transcript-differentiating sequences.

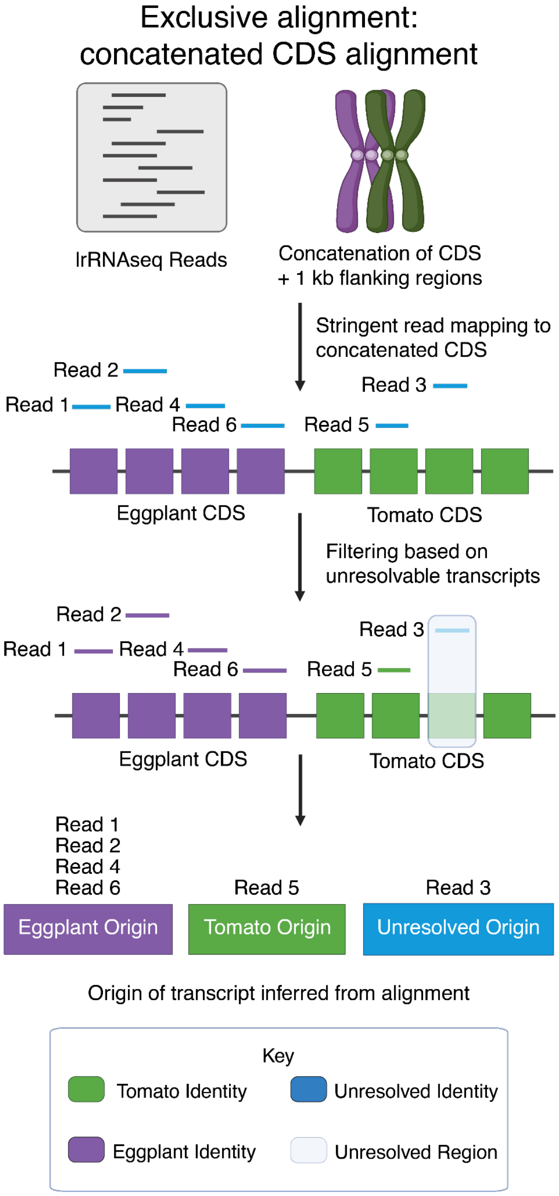



**Supplemental Figure 7**. An exclusive alignment-based analysis leveraging stringent mapping to a concatenated CDS and post-alignment gene filtering (unresolvable genes represented with translucent boxes). Made with Biorender.

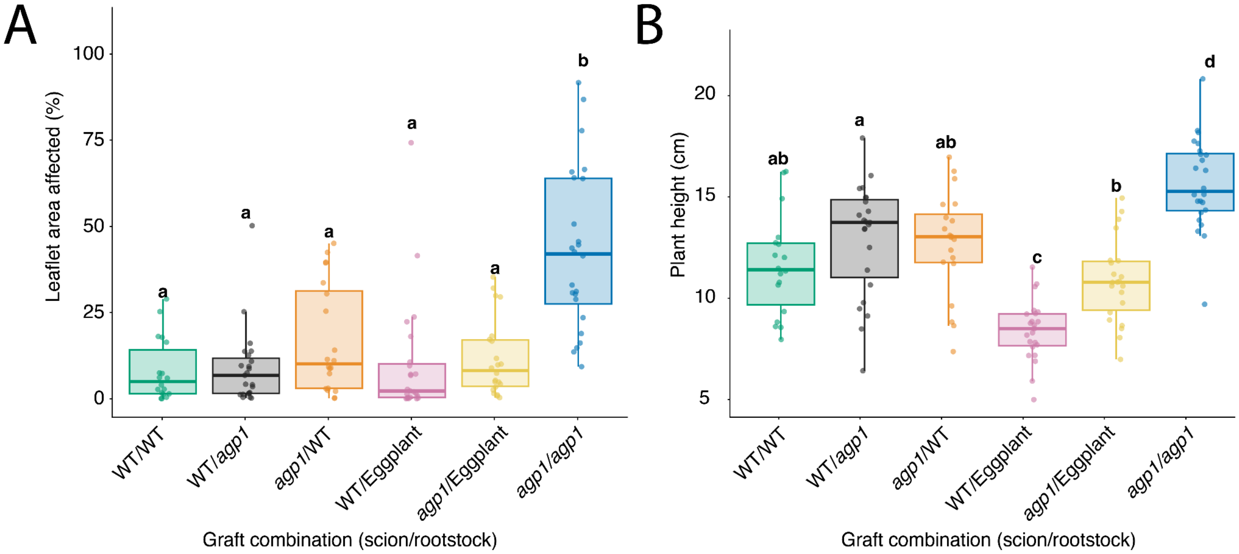


**Supplemental Figure 8**. Repeated quantification of edema-associated damage and plant height across *Slagp1* graft combinations using Randomized Complete Block Design (RCBD). **(A)** Quantification of edema and damage, expressed as the percentage of affected area on the terminal leaflet of the third true leaf. **(B)** Quantification of plant height (cm) across graft combinations. Statistical analyses were performed using linear models incorporating graft combination and block as explanatory factors, accounting for the RCBD. Treatment means were estimated using estimated marginal means (EMMs), and pairwise comparisons between graft combinations were performed using Tukey's honestly significant difference adjustment. Different letters indicate statistically significant differences between graft combinations (Tukey-adjusted $p < 0.05$). Points represent individual plants, and error bars represent 95% confidence intervals of the estimated marginal means.

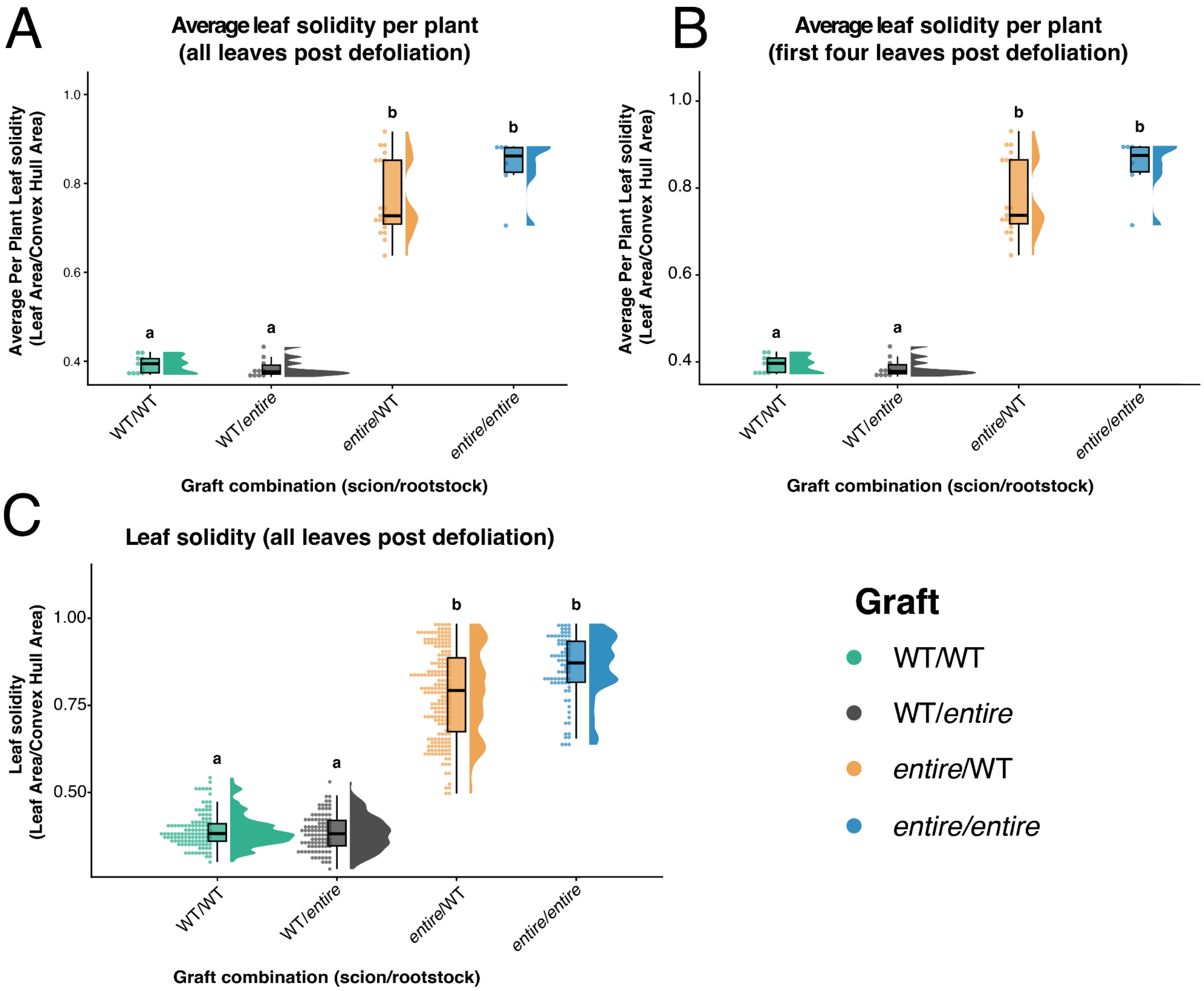


**Supplemental Figure 9**. Quantification of leaf solidity (leaf area/convex hull area) following graft-mediated rescue of the *entire* mutant phenotype. **(A)** Comparison of average leaf solidity across grafted plants considering all leaves produced following post-grafting defoliation. We determined statistical significance using linear mixed-effects models, followed by estimated marginal means and Tukey-adjusted pairwise comparisons. Statistical significance was defined as $P < 0.05$. **(B)** Comparison of average leaf solidity across grafted plants considering the first four leaves produced following post-grafting defoliation. Restricting the analysis to the first four leaves allows comparison of graft-combination effects across a consistent developmental window and assesses early leaf rescue following defoliation. We determined statistical significance using linear mixed-effects models, followed by estimated marginal means and Tukey-adjusted pairwise comparisons. Statistical significance was defined as $P < 0.05$. **(C)** Comparison of leaf solidity across all leaves produced following post-grafting defoliation. We determined statistical significance using linear mixed-effects models, followed by estimated marginal means and Tukey-adjusted pairwise comparisons. Statistical significance was defined as $P < 0.05$.

**Supplemental Table 1.** Modules in WGCNA analysis significantly correlated with diurnal time.

| WGCNA Network | Module Identity | Cut-off for Significance | Positive or Negative Correlation | Module Membership (# of genes) |
|---|---|---|---|---|
| Eggplant/Eggplant Root | M4 | $r > 0.8$, padj $< 0.05$ | Positive | 750 |
| Eggplant/Eggplant Shoot | M12 | $r > 0.8$, padj $< 0.05$ | Positive | 478 |
| Eggplant/Tomato Root | M36 | $r > 0.8$, padj $< 0.05$ | Positive | 79 |
| Eggplant/Tomato Root | M41 | $r > 0.8$, padj $< 0.05$ | Positive | 33 |
| Tomato/Eggplant Root | M35 | $r > 0.8$, padj $< 0.05$ | Positive | 135 |
| Tomato/Eggplant Root | M18 | $r > 0.8$, padj $< 0.05$ | Positive | 330 |
| Tomato/Eggplant Shoot | M30 | $r > 0.8$, padj $< 0.05$ | Positive | 146 |
| Tomato/TomatoRoot | M13 | $r > 0.8$, padj $< 0.05$ | Positive | 461 |
| Eggplant/Eggplant Root | M61 | $r > -0.7$, padj $< 0.05$ | Negative | 92 |
| Eggplant/Eggplant Shoot | M20 | $r > -0.7$, padj $< 0.05$ | Negative | 315 |
| Eggplant/Tomato Shoot | M29 | $r > -0.7$, padj $< 0.05$ | Negative | 104 |

**Supplemental Table 2.** Differential Gene Expression (DGE) analysis using Likelihood Ratio Test (LRT) time-course results further support that our interspecies graft combination has minimal influence on global expression patterns.

| Differential Gene Expression (DGE) Comparison | # of genes showing graft-type-specific response over time | Cut-off for Significance |
| --- | --- | --- |
| Eggplant/Eggplant Shoot VS Eggplant/Tomato Shoot | 40 | padj $< 0.05$ |
| Eggplant/Eggplant Root VS Tomato/Eggplant Root | 23 | padj $< 0.05$ |
| Tomato/Tomato Root VS Eggplant/Tomato Root | 6 | padj $< 0.05$ |
| Tomato/Tomato Shoot VS Tomato/Eggplant Shoot | 7 | padj $< 0.05$ |

**Supplemental Table 3**. Orthologs from long-read RNA sequencing mobile mRNA candidates.

| Eggplant Gene ID | Samples seen in | Reads seen | Tomato Gene ID | Samples seen in | Reads seen | Found in Illumina data? | Tomato functional annotation |
| --- | --- | --- | --- | --- | --- | --- | --- |
| g12119 | 1 | 1 | Solyc02g088560 | 1 | 1 | Yes; high confidence | Cyclic nucleotide-gated ion channel |
| g19784 | 1 | 1 | Solyc04g076850 | 1 | 3 | Yes; low confidence | *entire* (classical leaf shape mutant) |
| g40146 | 2 | 4 | Solyc09g010630 | 2 | 7 | Yes; medium confidence | HSC2-like |
| g40746 | 1 | 3 | Solyc09g005010 | 1 | 7 | Yes; high confidence | Importin subunit beta-1 (AHRD V3.3*** A0A2G3BM60_CAPCH) |
| g46176 | 1 | 3 | Solyc10g085020 | 1 | 1 | Yes; medium confidence | Tubulin beta chain (AHRD V3.3*** A0A1U8EHY4_CAPAN) |

**Supplemental Table 4**. Fisher's exact test contingency table for 5 orthologs found in long-read mobile data. Among 17,347 tomato and eggplant ortholog pairs, 228 tomato genes and 80 eggplant genes were identified as mobile in the long-read sequencing data and as having a syntenic ortholog in the respective species. Under a null model assuming independence of mobility between species, the expected number of shared mobile orthologs was 1.05. However, 5 shared mobile orthologs were observed, corresponding to a 4.76-fold enrichment over expectation. Fisher’s exact test (hypergeometric test) indicated this overlap was significant (OR = 5.10, $P(X \geq 5) \approx 7.7 \times 10^{-3}$ with a Poisson model), suggesting mobility is non-randomly conserved between tomato and eggplant orthologs.

| | Eggplant Mobile Ortholog | Eggplant Mobile Not Ortholog Mobile | Total |
|---|---|---|---|
| Tomato Mobile Ortholog | 5 (0.029%) | 223 | 228 (1.31%) |
| Tomato Mobile Not Ortholog Mobile | 75 | 17,044 | 17,119 |
| Total | 80 (0.46%) | 17,267 | 17,347 |

**Supplemental Table 5**. Results of CRISPR-P 2.0 software[38] to evaluate potential off-target mutations caused by CRISPR-Cas9 in the *Slagp1* mutant. These sites were amplified and sequenced in the mutants. No off-target mutations were identified in the *Slagp1* mutant.

| Guide | Sequence | Off-target score | Mismatches | Locus | GeneID | Region | Forward Primer | Reverse Primer |
|---|---|---|---|---|---|---|---|---|
| gRNA 1 | TGATGACCAAACCTCCATGATGG | 0.443 | 4MMs | ch11:-31516013 | gene:Solyc11g045270.2 | intron | CCTGAACAACTGGCCATGAG | CCACACCCGTCTCAGATTCT |
| gRNA 1 | TGCCACCCACTCCCCTATGAGGG | 0.058 | 4MMs | ch10:-50846985 | - | Intergenic | AGGCAGTTTACACCATCCCA | CCATTCGCGGACTACCTCTT |
| gRNA 1 | TGCTGCACAATCCACCATTGTAG | 0.035 | 4MMs | ch05:+38789789 | - | Intergenic | GCATTGCCTCTTCACTTCGT | GGGTAGCATGGTGAGAGACA |
| gRNA 2 | GACAGATAGTGGCGGAGACATGG | 0.190 | 4MMs | ch01:+39005454 | gene:Solyc01g038235.1 | UTR | TGGAAGCTTGGTCAAACAGG | AGGCGTGCGAGATATTGATC |

| | | | | | | | | |
|---|---|---|---|---|---|---|---|---|
| gRNA 2 | CCTTGGACTACTCATACTATTGG | 0.190 | 4MMs | ch00:+10592508 | - | Intergenic | AACACGGATGGAAGATGGGT | TACGATCGTGTGTCCTGTCC |
| gRNA 2 | CCTTGGACTACTCATACTATTGG | 0.190 | 4MMs | ch01:+37019020 | - | Intergenic | ACGCACGGTCAGATGATGTA | CGACCATGTGCGCTATCAAA |
| gRNA 2 | CCTTGGACTACTCATACTATTGG | 0.190 | 4MMs | ch00:+10878696 | - | Intergenic | TTGGATGATGTCGACGTGGA | GCCCGACATATCCTGACCTT |
| gRNA 2 | CCTTGGACTACTCATACTATTGG | 0.190 | 4MMs | ch01:+37045765 | gene:Solyc03g120140.3 | Intergenic | TTGGATGATGTCGACGTGGA | GCCCGACATATCCTGACCTT |
| gRNA 2 | ACGAGGAGGACTCATACCAGAGG | 0.147 | 4MMs | ch03:+70111923 | - | CDS | AGCTTCCTGATGAGTTGGCT | AACGGTGAAGTTCCTGTTGC |

**Supplemental Dataset 1**. Relevant files from Weighted Gene Coexpression Analysis (WGCNA)
(see supplemental data folder)

**Supplemental Dataset 2**. Relevant files from Differential Gene Expression (DGE) analysis
(see supplemental data folder)

**Supplemental Dataset 3**. Relevant files from Differential Gene Expression (DGE) analysis using Likelihood Ratio Test (LRT) time-course results
(see supplemental data folder)

**Supplemental Dataset 4**. Summary of mobility analysis for all genes annotated in eggplant and tomato. This includes endogenous source and mobile expression in TPM.
(see supplemental data folder)

**Supplemental Dataset 5**. Motif enrichment in mobile datasets identified with MEMEsuite.
(see supplemental data folder)

**Supplemental Dataset 6**. Eggplant gene annotation in fasta format.
(see supplemental data folder)
